# Increasing body size over four decades in the Sandhill Cranes (*Antigone canadensis*)

**DOI:** 10.64898/2026.12.16.774371

**Authors:** Chauncey R. Gadek, Oona M. Takano, Ethan F. Gyllenhaal, Tim Mitchusson, C. Gregory Schmitt, Erin R. Duvuvuei, Christopher C. Witt

## Abstract

Body size reflects a balance among competing ecological and physiological demands, and environmental change can alter that balance. Declining body size in birds has been a prevailing finding of recent studies, consistent with an adaptive response to climate warming that facilitates heat dissipation, following Bergmann’s rule. Thermal constraints, however, are not the dominant determinants of body size in every lineage. In cranes, migratory flight imposes energetic constraints on body size, such that the longest-distance migrants are smallest despite breeding in the coldest environments. Furthermore, their elongated tracheae, which exaggerate apparent body size during vocal displays, provide evidence of persistent sexual or social selection favoring larger size. Here, we asked whether recent morphological changes in cranes are consistent with the thermoregulatory predictions of climate warming or the relaxation of energetic constraints by agricultural food subsidies. We leveraged four decades of hunter check-station measurements of 10,903 *Antigone canadensis* (Sandhill Cranes) representing two subspecies that differ nearly two-fold in mass. Adult body mass increased by ∼10% in *A. c. canadensis* and ∼5% in *A. c. tabida*, and structural size increased in both taxa. The longer-distance migrant, *A. c. canadensis*, also exhibited substantial increases in body condition; *A. c. tabida* exhibited increases in structural size and relative leg length without improved body condition. We propose that agricultural food subsidies along migration routes and on wintering grounds have relaxed energetic constraints that historically limited crane body size, allowing selection favoring larger bodies to become more efficacious. Our findings contrast sharply with the body size declines reported for many other birds during recent warming and suggest that anthropogenic landscape modifications can alter taxon-specific evolutionary tradeoffs involving food availability, locomotory energetics, thermoregulation, and sexual selection.

**LAY SUMMARY:** Many animal species have become smaller over recent decades, causing scientists to ask whether shrinking bodies are a universal response to climate warming. Cranes may respond differently because their body size reflects a balance between the costs of flight and the social and sexual advantages of being larger. We analyzed Sandhill Crane measurements taken by New Mexico’s hunter check station program over four decades, representing >10,000 individuals from two taxa. Instead of becoming smaller, both crane populations increased in skeletal measurements and body weight. We suggest that increasingly abundant agricultural food resources for cranes, including some deliberately provided by wildlife managers, have reduced the energetic limits on maintaining larger bodies. Warming does not affect all animal species similarly because thermal limits on body sizes are not universal. Cranes are an unfolding evolutionary story — sexual selection is driving them to be larger now that anthropogenic food subsidies have reduced the risks associated with less efficient flight.

## INTRODUCTION

“The mere size of the bag indicates little as to a man’s prowess as a hunter, and almost nothing as to the interest or value of his achievement.” – Theodore Roosevelt, 1910

Body size is a fundamental trait that influences nearly every aspect of ecology, physiology, life history, and performance (Peters 1983, Calder 1984, Schmidt-Nielsen 1984). Larger individuals may benefit from enhanced competitive ability, heat conservation, and reproductive success (Langston et al. 1990, Cooch et al. 1992, Blanckenhorn 2000, Candolin and Voigt 2001), whereas smaller individuals may benefit from reduced energetic demands, heat dissipation, and earlier maturation (Kooijman 1986, Bonner 2024). Environmental change can alter the balance among these competing selective pressures, driving body size evolution (Gardner et al. 2011, Yom-Tov and Geffen 2011).

Recent climate warming has renewed interest in body size change, with declines reported across bird taxa (Goodman et al. 2012, Gardner et al. 2019, Ryding et al. 2024). These changes are consistent with Bergmann’s Rule, whereby smaller bodies facilitate heat dissipation through higher surface area-to-volume ratios (Bergmann 1847, Rensch 1938, Mayr 1956). Long-term studies have documented such declines in migratory and resident birds across four continents (Yom-Tov 2001, Gardner et al. 2011, Weeks et al. 2020, Jirinec et al. 2021, Youngflesh et al. 2022, Ryding et al. 2024). Warming has also been associated with increasing appendage length, consistent with Allen’s Rule (Allen 1877, Millien et al. 2006, Ryding et al. 2021, Baldwin et al. 2023). Decreasing body size and increasing appendage size are thus increasingly viewed as widespread responses to contemporary warming (Gardner et al. 2011, Ryding et al. 2021).

Temperature, however, is only one of many selective forces shaping body size (Blanckenhorn 2000, Yom-Tov and Geffen 2011). Migratory flight can impose strong energetic and aerodynamic constraints (Fiedler 2005, Förschler and Bairlein 2011), whereas sexual selection and social competition often favor larger individuals (Blanckenhorn 2000). Body size thus reflects a compromise among selective pressures (Roff 2002). Changes in resource availability may shift this balance by altering the energetic costs of maintaining or moving a large body, producing responses that differ from predictions based solely on warming (Guillemain et al. 2010, Yom-Tov and Geffen 2011).

*Antigone canadensis* (Sandhill Cranes) provide an exceptional opportunity to investigate these competing forces. The species exhibits nearly two-fold body size variation between subspecies, yet the smaller *A. c. canadensis* breeds at higher latitudes and migrates much farther than the larger *A. c. tabida* (Figure 1A). This reversal of Bergmann’s Rule appears to reflect selection for smaller body size imposed by long-distance migration (Jones and Witt 2014). Conversely, intense territorial interactions (Drewien 1973, Bennett and Bennett 1992) and elongated tracheae that acoustically exaggerate apparent body size suggest persistent social and sexual selection favoring large size (Jones and Witt 2014). Sandhill Cranes are among the most intensively managed birds in North America (Sharp et al. 2005). Agricultural food subsidies can alter body mass and condition in game birds (Guillemain et al. 2010). In the Middle Rio Grande Valley of New Mexico, where both subspecies winter, managers have provided supplemental corn since the early 1990s to reduce agricultural conflicts and support wintering cranes (United States Department of Agriculture (USDA) 2009, Boggie et al. 2018, 2023). Throughout migration and winter, cranes *rely on* agricultural landscapes that provide concentrated food resources, including waste grain and the arthropod and small vertebrate fauna of irrigated fields (Donnelly et al. 2021). These resources may relax energetic constraints on body size by reducing the amount of flapping flight required to locate food, increasing energy available to support flight, or both. Anthropogenic food subsidies may thus allow selection favoring larger individuals to be expressed more strongly.

**Figure. 1.**
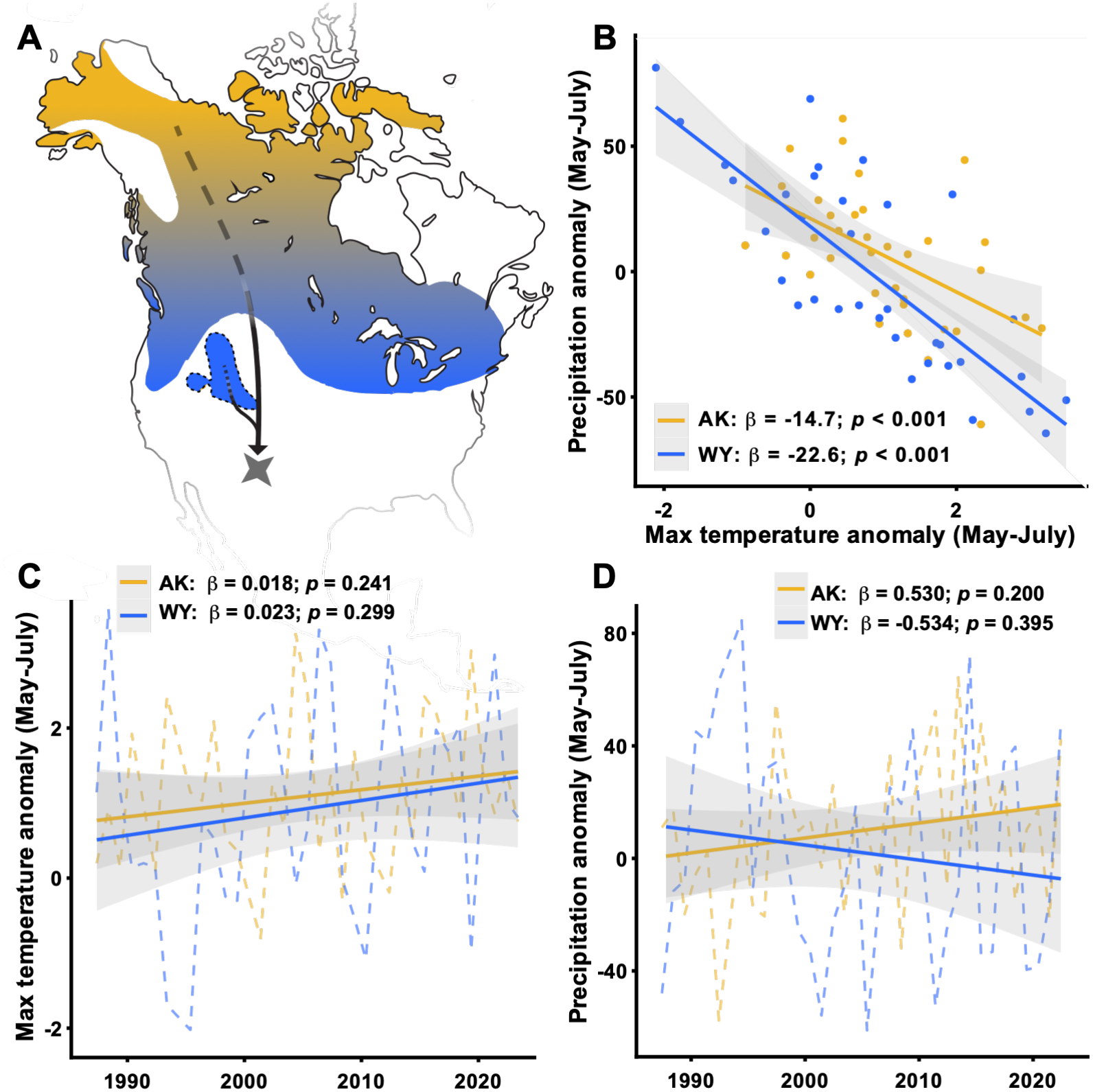
(**A**) Approximate breeding distribution of *A. canadensis* subspecies (blue: *A. c. tabida*; yellow: *A. c. canadensis*); intergradation of colors represents clinal body size variation from larger *A. c. tabida* to smaller *A. c. canadensis.* (**B**) Associations between climate variables for each subspecies; points indicate annual statewide values; solid lines and grey bands indicate linear model estimates and 95% CIs. (**C, D**) Temporal trends in each climate measures over study period; dashed lines connect annual values over time; solid lines and grey bands indicate linear model coefficient estimates and CIs.

Here we leveraged the scientific contributions of thousands of licensed hunters who brought 10,903 cranes to check stations operated by the New Mexico Department of Wildlife (NMDOW, formerly New Mexico Department of Game and Fish) during 1983–2023. We used these data to test for temporal changes in body size and shape of adult and immature cranes of both subspecies. If thermal constraints dominate recent body size change, cranes should exhibit declining body size, as reported for many other birds. Alternatively, increased resource availability may have relaxed energetic constraints, allowing stable or increasing body size despite warming. Given differences in migration distance, breeding latitude, and breeding environment, we also asked whether morphological trajectories differed between subspecies.

## METHODS

### Crane morphometric data

Since 1981, Sandhill Cranes have been hunted on their wintering grounds in New Mexico. The New Mexico Department of Wildlife (NMDOW) requires hunters to bring harvested cranes to check stations for demographic and morphological measurements. We obtained data for 10,903 cranes harvested during November–February of 1983–2023 in six counties in central and southern New Mexico. 89% of crane records were from two counties (Socorro and Valencia) in the Middle Rio Grande Valley (MRGV) management area. Measurements included mass (g), tarsus length, wing chord, anterior culmen, and posterior culmen (all mm), following Schmitt and Hale 1997. NMDOW personnel classified birds as adult (n = 9,937) or immature (n = 1,556; approximately 5–8 months old) using head and neck plumage and iris color. Mass was measured with digital or spring scales, but scale type was not recorded for individual observations. We standardized and merged pre-2012 and 2012–2023 harvest records. All analyses were performed using R (v4.1.2; R Core Team 2026) unless otherwise noted.

### Subspecies classification

We classified Lesser (*A. c. canadensis*) and Greater (*A. c. tabida*) Sandhill Cranes using tarsus length, the strongest morphometric discriminator. In 147 individuals assigned to subspecies by genomic PCA using adegenet (Jombart 2008, Gyllenhaal et al. in prep), the optimal threshold was 207 mm, with 100% accuracy at thresholds of 205–209 mm. Based on the minimum distance of training individuals from the threshold (2 mm), we classified birds with tarsus < 205 mm as *A. c. canadensis* and ≥ 209 mm as *A. c. tabida*, excluding 194 individuals in the intervening uncertainty band.

### Sex classification

We used field-recorded sex rather than logistic regression predictions because genetically sexed training birds (n = 147, 2009–2023) averaged 268 g heavier than the broader harvest population. Genetic sex was determined from relative Z-chromosome read depth (unpublished data). Field assignments disagreed with genetic sex in 2.2% of cases (3/136), potentially underestimating errors in the broader dataset because training specimens were dissected by experienced researchers under laboratory conditions. To assess sensitivity, we randomly reassigned sex labels at error rates of 0–25% in 5% increments (500 iterations per rate) and recalculated linear temporal slopes for mass. Slopes and significance were robust to error rates up to 25% (Figure S2).

### Data cleaning

Of the remaining 10,709 individuals, we further excluded birds with missing year or sex, and all 1983 observations (insufficient sample size), removing another 1,177 individuals. We then flagged missing or implausible measurements (tarsus < 100 or > 400 mm, wing chord > 1,000 mm, anterior culmen > 200 mm, posterior culmen > 250 mm, mass ≤ 1,000 g). Among flagged measurements, we excluded birds with any measurement outside subspecies-specific ranges informed from the genetically confirmed dataset (n = 147), expanded by 30% to accommodate natural variation. This removed 44 adult and five immature birds.

Remaining extreme observations were downweighted using a Student’s t error distribution in all models. Final datasets comprised 8,492 adults (A. c. *canadensis*: 861 females, 807 males; A. c. *tabida*: 3,137 females, 3,687 males) and 1,185 immatures (*A. c. canadensis*: 144 females, 179 males; A. c. *tabida*: 338 females, 524 males).

### Body size metrics

Using the R stats package, we computed two principal component analyses (PCA) within each subspecies × sex × age group to isolate within-group variation: PC1-full (all five measurements) and PC1-nomass (four linear measurements). Loadings were similar across groups, with PC1 explaining 46–68% of variance. Signs were standardized so positive values indicate larger body size.

We calculated scaled mass index (SMI) (Peig and Green 2009) as a measure of body condition within each group by scaling mass to mean group tarsus length using the allometric exponent from the regression of log(mass) on log(tarsus). To quantify shape, we calculated residuals from log-log regressions of anterior culmen, posterior culmen, and wing chord on mass within each subspecies–sex group. Positive residuals indicate measurements larger than expected for body mass.

### Climate data

We obtained statewide May–July temperature anomalies from the NOAA Global Surface Temperature Dataset (Huang et al. 2026) and precipitation anomalies from the same source for Alaska (*A*. *c. canadensis* breeding area) and Wyoming (*A. c. tabida* breeding area), relative to 1901–2000. Anomalies were assigned by subspecies and harvest year, centered, and scaled to unit standard deviation. For each subspecies, we used linear models to assess covariation between climate predictors (Figure 1B) and their temporal trends (Figure 1C, 1D). *Anomalous body mass decline in A. c. tabida, 2012–2015.* Mass declined sharply in *A. c. tabida* during 2012–2015, but not in *A. c. canadensis*, and recovered by 2016 (Figure S1). Unchanged linear measurements suggest either a data anomaly or a transient decline in condition. Supplementary analyses indicated potential data quality issues; Vanausdall et al. 2026 excluded these years from a study using much of the same dataset, citing personnel changes. We modeled *A. c. tabida* mass, PC1-full, and SMI with and without 2012–2015 records and excluded those years when fitting log-log regressions for allometric residuals to avoid bias from anomalously low masses.

### Models of body size

We modeled temporal and climatic trends using Bayesian linear mixed models in R with *brms* (Bürkner 2017), separately for each subspecies, age group, and response. Responses included mass, SMI, PC1-full, PC1-nomass, tarsus, wing chord, posterior culmen, and allometric residuals of anterior culmen, posterior culmen, and wing chord.

All models included a linear year trend (scaled by the standard deviation of sample year), sex as a fixed effect, and a random year intercept. We included current-year breeding ground climate predictors for mass, SMI, PC1-full, and wing chord in both age groups because these traits may reflect recent resource availability. Wing chord partly reflects primary feather length, determined during post-breeding molt on or near breeding grounds and linked experimentally to body condition (Pap et al. 2008). Skeletal dimensions are fixed early in life (Ricklefs 1973, Starck and Ricklefs 1998), and harvested adults represent cohorts spanning more than 30 years (Mitchusson 2003, Drewien et al. 2010). We therefore excluded climate predictors from adult models of skeletal measurements, PC1-nomass, and skeletal allometric residuals. We included climate predictors in all immature models because their measurements may reflect natal breeding season conditions.

To test for changes in geographic composition of the wintering population, we repeated mass and tarsus models using only birds from the MRGV, excluding birds from the lower Rio Grande Valley, Gila River drainage, and eastern plains. Intermediate-sized cranes may originate at intermediate breeding latitudes and correspond to birds formerly classified as *A. c. rowani* (Johnson et al. 2005). To test whether changing representation of these birds explained temporal trends, we repeated mass and tarsus models excluding birds with tarsus lengths of 189–243 mm, the range reported for *A. c. rowani* in southern and central Canada (Johnson et al. 2005).

We fitted models using Hamiltonian Monte Carlo (four chains, 10,000 iterations each, 5,000 warmup, thinning interval 10; 2,000 posterior draws) and default weakly informative *brms* priors (Bürkner 2017). We assessed convergence using trace plots, rank-normalized R̂ ≤ 1.01, and bulk and tail effective sample sizes > 400 (100 per chain; Vehtari et al. 2021). All models converged (R̂ ≤ 1.00; effective sample sizes > 700). We calculated Bayesian R² for each model. Student’s t degrees of freedom ranged from 2.4 to 25.8, with lower values (heavier tails) in *A. c. canadensis* models. We report posterior means and 95% credible intervals (CrI) for all parameter estimates. Standardized coefficients (per SD of predictor) are presented for cross-variable comparison; back-transformed estimates in original units (e.g., g/yr, mm/yr) are provided for interpretability.

## RESULTS

### Adult size change over time

Adult *A. c. canadensis* increased in mass over the sampling period (7.83 g/year [95% CrI: 5.22, 10.49], 282 g (9.58%) over 36 years; Figure 2A, B, Table S1). After excluding anomalous low-mass years (2012–2015), body mass of adult *A. c. tabida* increased (6.71 g/year [95% CrI: 3.58, 9.86], 242 g (5.01%) over 36 years; Figures 2A, B, 3, Table S1). Breeding-ground maximum temperature and average precipitation anomalies were not associated with adult body mass in *A. c. tabida,* but both were negatively associated with body mass in adult *A. c. canadensis* (maximum temperature anomaly: -35.17 [CrI: -67.76, -2.97]; average precipitation anomaly: -1.65 [CrI: -2.80, -0.122]; Figure 3, Table S1). PC1 including all linear measurements and excluding body mass, which we interpret as an index of structural size that is independent of transient changes in body condition, increased significantly over time for both adult *A. c. canadensis* (0.010 [95% CrI: 2.15 × 10^-3^, 0.019]) and *A. c. tabida* (0.015 [95% CrI: 8.16 × 10^-3^, 0.023]; Figures 2C, D, 3, Table S1).

**Figure. 2.**
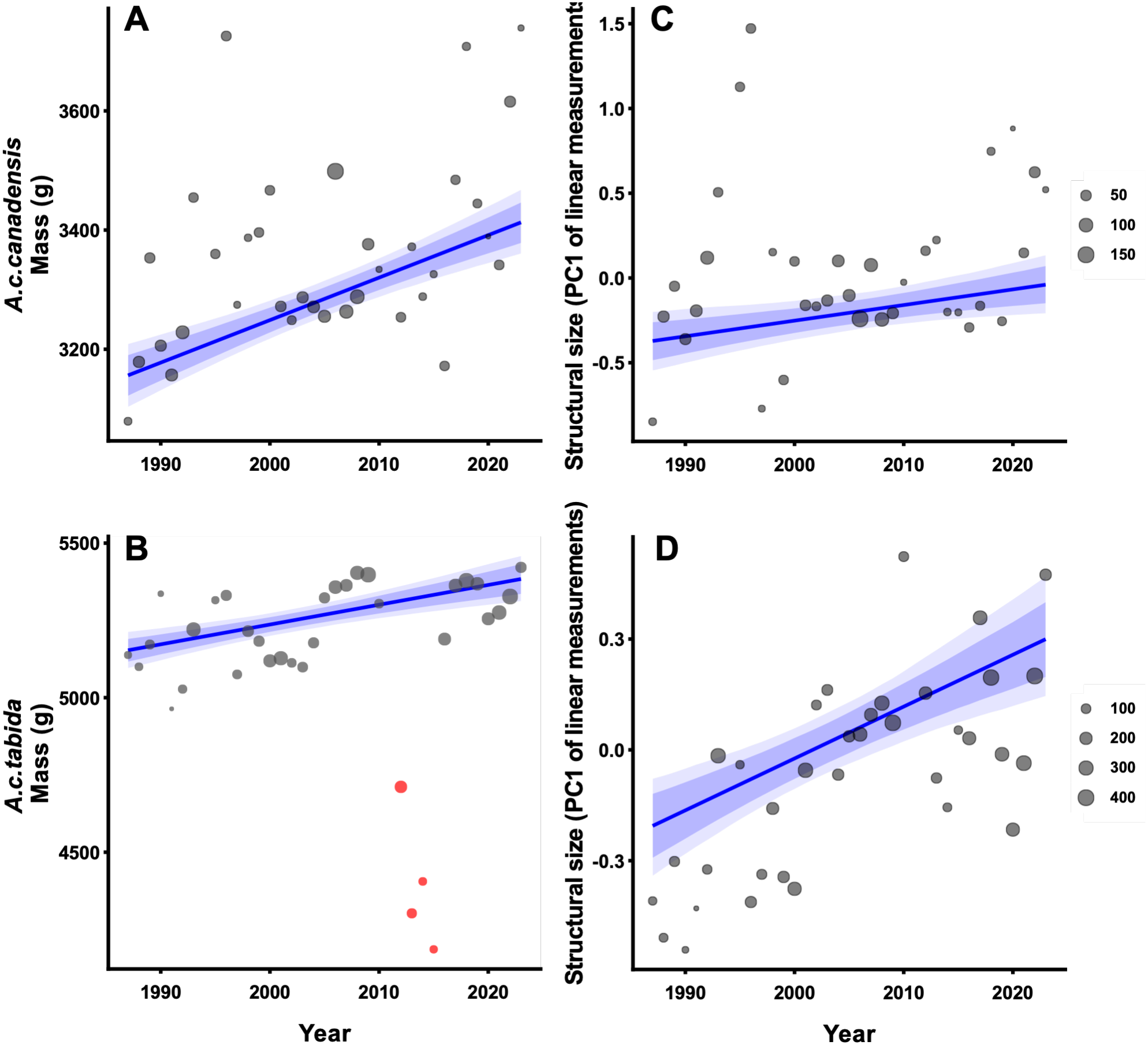
Temporal trends in adult mass (**A, B**) and a measure of structural body size (PC1 of bill and leg measurements) (**C, D**) over 36 years. Mass predictions are from the Bayesian models (year + breeding ground temperature + precipitation + sex), with climate variables held at their standardized mean and year-level random intercepts excluded; structural size models do not include climate predictors. Dark and light bands represent 80% and 95% CrI, respectively. Points show annual means scaled by sample size. Red points indicate anomalous *A. c. tabida* observations from 2012–2015 (excluded from model fitting).

**Figure. 3.**
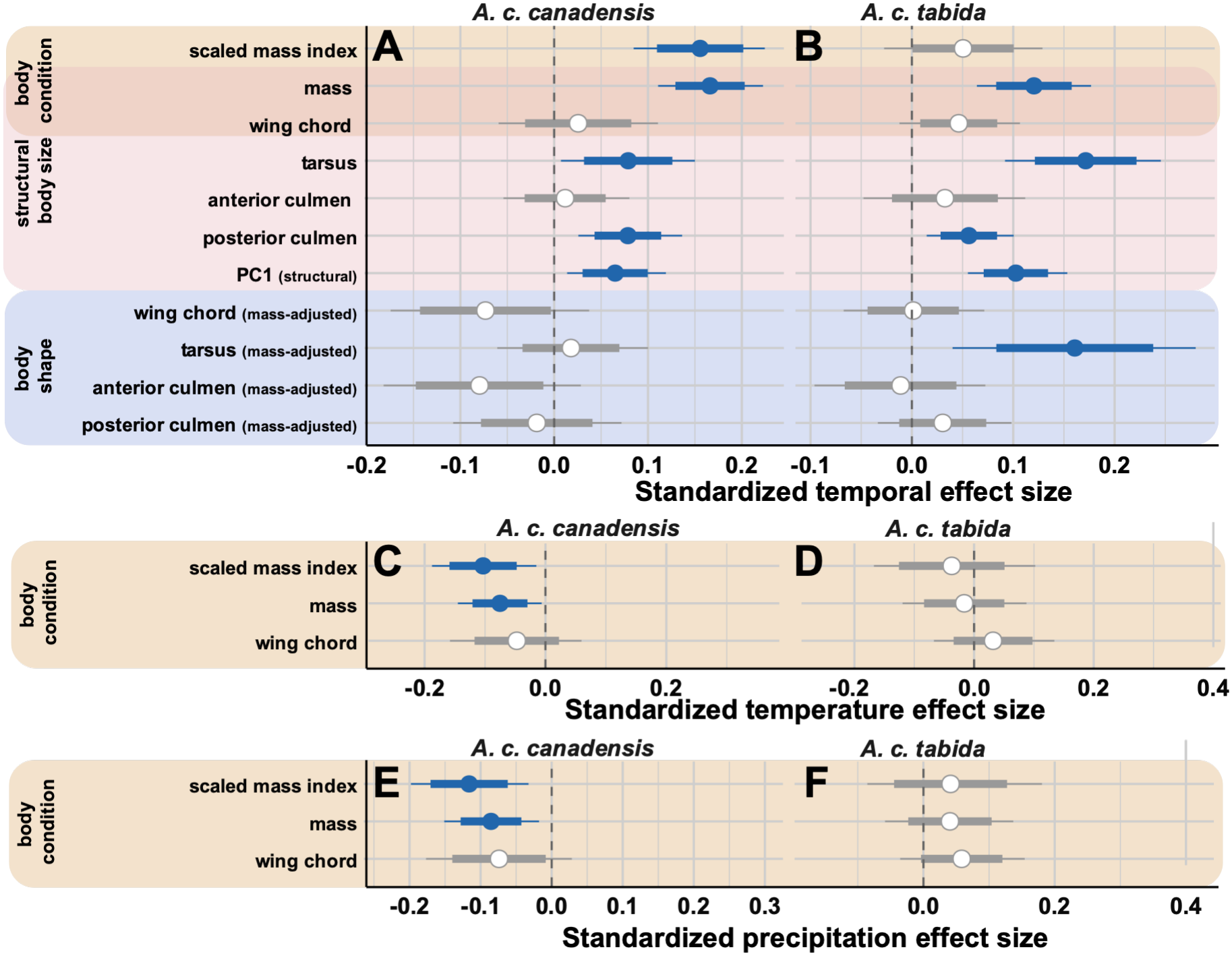
Standardized effect sizes per standard deviation of year (**A**, **B**), maximum temperature anomaly (**C**, **D**), and average precipitation anomaly (**E**, **F**) for adult *A. c. canadensis* (**A**, **C**, **E**) and *A. c. tabida* (**B**, **D**, F). Highlighting denotes body condition (orange), structural body size (pink), and body shape (purple); mass and wing chord belong to both condition and structural size categories. Bayesian mixed models included year and sex as predictors, with climate predictors in some body condition models. Points represent posterior means; thick and thin bars indicate 80% and 95% credible intervals (CrI), respectively. Blue indicates effects whose 95% CrI excludes zero; grey indicates otherwise. Estimates for mass, SMI, and body shape in adult *A. c. tabida* exclude anomalous low-mass years (2012–2015).

### Drivers of adult body condition

Body condition (SMI) showed a clear increasing temporal trend for adult *A. c. canadensis* (6.66 g/year [95% CrI: 3.63, 9.61]; Figures 3A, 4A, 4B, Table S1). After removing the anomalous low-mass years observed in *A. c. tabida,* body condition showed no trend over time (Figures 3B, 4C, 4D). Body condition for *A. c. canadensis* adults was inversely correlated with breeding-ground climatic variables (maximum temperature anomaly: - 43.8 g/°C [CrI: -79.74, -6.42]; average precipitation anomaly: -2.04 g/mm [CrI: -3.29, -0.26]; Figures 3C, 3E, 4, Table S1). Body condition for adult *A. c. tabida* (excluding low-mass years) was not associated with either maximum temperature anomaly or average precipitation anomaly (Figures 3D, 3F, 4C, Table S1). Wing chord showed no association with year, maximum temperature anomaly, or average precipitation anomaly (Figure 3A–F, Table S1).

**Fig. 4.**
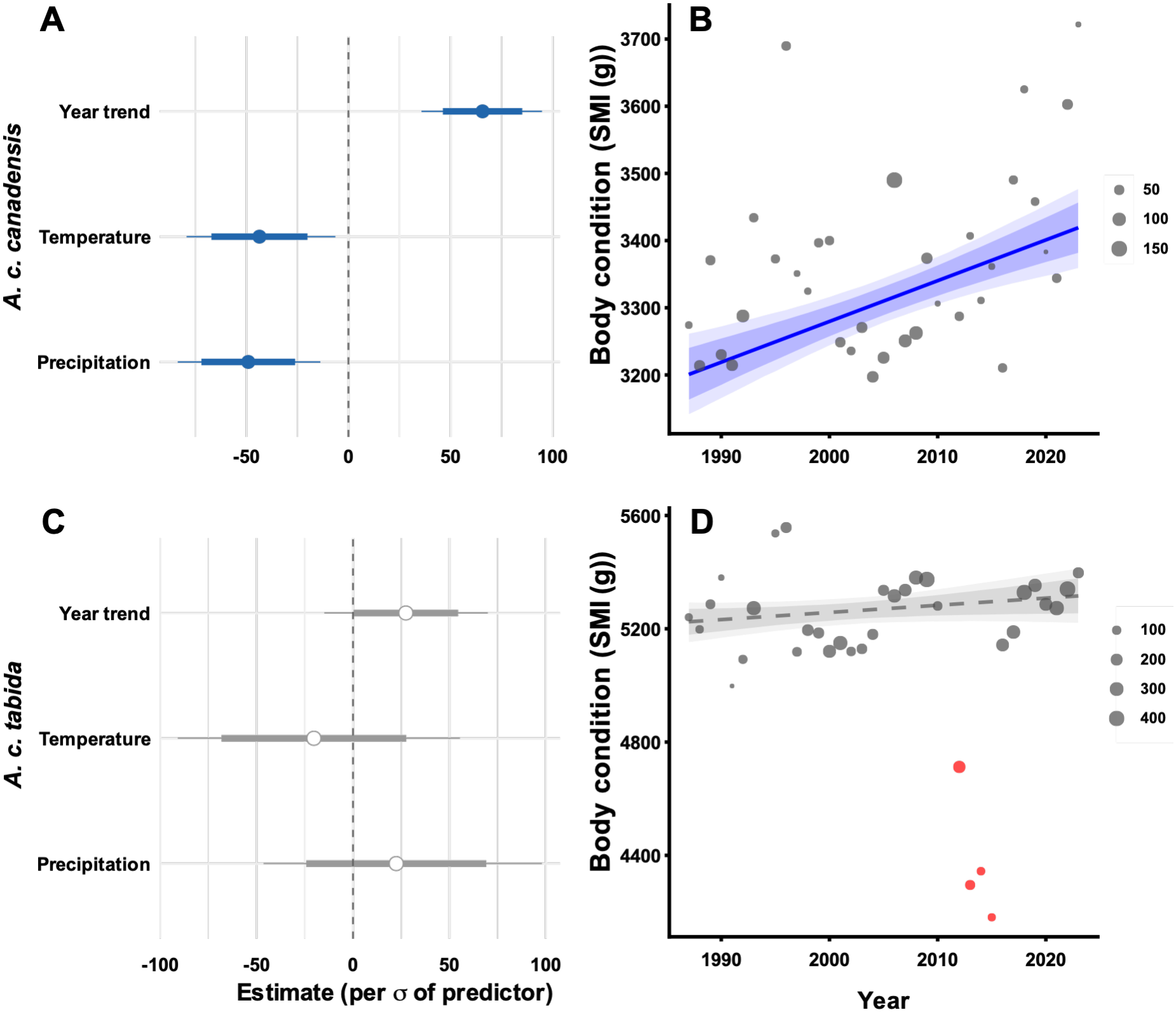
Temporal trends and climatic effects on body condition (SMI) of adult *A. c. canadensis* (**A**, **B**) and *A. c. tabida* (**C**, **D**). Panels A and C show posterior estimates from Bayesian mixed models with standardized predictors (year, breeding ground maximum temperature and precipitation anomalies, and sex). Points represent posterior means; thick and thin bars indicate 80% and 95% credible intervals (CrI), respectively. Panels **B** and **D** show predicted population-level SMI trends with climate predictors held at their means and year-level random intercepts excluded. Blue parameters and solid blue trends have 95% CrI excluding zero; dashed grey trends indicate otherwise. Dark and light shading indicate 80% and 95% CrI, respectively. Points represent annual mean SMI, with point size proportional to sample size. Red circles (**D**) indicate anomalous low-mass years excluded prior to SMI calculation.

### Adult shape change over time

Skeletal measures showed similar temporal patterns in both subspecies. Tarsus length increased over time for adult *A. c. canadensis* (0.10 mm/year [95% CrI: 0.01, 0.19], 3.5 mm (1.97%) over 36 years; Figure 3A, Table S1) and adult *A. c. tabida* (0.22 mm/year [95% CrI: 0.11, 0.32], 7.9 mm (3.57%) over 36 years; Figure 3B, Table S1). Anterior culmen length showed no trend over time (Figure 3A, 3B). Posterior culmen (bill) length increased in both adult *A. c. canadensis* (0.05 mm/year [95% CrI: 0.01, 0.09], 2.0 mm (2.85%) over 36 years; Figure 3A, Table S1) and *A. c. tabida* (0.04 mm/year [95% CrI: 0.01, 0.07], 1.4 mm (1.53%) over 36 years; Figure 3B, Table S1).

When allometrically corrected for body mass, anterior and posterior culmen lengths showed no change over time for either subspecies (Figure 3A, 3B, Table S1). While allometrically corrected tarsus length showed no temporal trend in adult *A. c. canadensis* (Figure 3A, Table S1), it did increase over time in adult *A. c. tabida* after removing anomalous observations from low-mass years (6.87 × 10^-4^ [95% CrI: 1.72 × 10^-4^, 1.20 × 10^-3^]; Figure 3B, Table S1).

### Mixed evidence of immature size change

Immature *A. c. canadensis* increased in mass over the 36-year study period (9.91 g/year [95% CrI: 5.25, 14.2], 357 g (13.6%) over 36 years; Figure S3A, Table S2). After excluding anomalous low-mass years, immature *A. c. tabida* showed no temporal trend in mass (Figure S3B). The mass of immature individuals of both subspecies was not associated with maximum temperature anomaly on the breeding grounds (Figure S3C, S3D, Table S2). Among immature A*. c. canadensis,* mass was negatively associated with average breeding-ground precipitation anomaly (-2.36 g/mm [95% CrI: -4.52, -0.24]; Figure S3E, Table S2). PC1 (excluding mass) for both subspecies showed no trends with temporal or climate variables (Figure S3, Table S2).

### Drivers of body condition in immatures

Body condition, represented by SMI, increased over time for *A. c. canadensis* (10.72 g/year [95% CrI: 6.41, 15.02], 386 g over 36 years; Figure S4A, S4B, Table S2) but the increase was not significant for *A. c. tabida* (Figure S4C, S4D, Table S2), even after removing anomalous low-mass years. As in adults, SMI of immature *A. c. canadensis* also showed significant negative associations with maximum temperature anomaly (-59.04 g/°C [95% CrI: -106.08, -11.43]; Figure S4A, Table S2) and average precipitation anomalies (-2.79 g/mm [CrI: -4.90, -0.78]; Figure S4A, Table S2) on the breeding grounds.

### Drivers of size and shape change in immatures

Associations of uncorrected linear measurements with year and maximum temperature anomaly varied between subspecies. Wing chord showed no association with year or climate variables for immature birds of both subspecies (Figure S3, Table S2). Anterior culmen length for immature birds of both subspecies showed no association with year or climate variables (Figure S3, Table S2). Posterior culmen length increased over time in immature *A. c. canadensis* (0.10 mm/year [95% CrI: 0.02, 0.18]; Figure S3A, Table S2) but not immature *A. c. tabida* (Figure S3B, Table S2). Breeding-ground maximum temperature and average precipitation anomalies were not associated with posterior culmen length of either subspecies (Figure S3C–F). Tarsus length showed no trend over the study period for immature *A. c. canadensis* or *A. c. tabida* (Figure S3A, S3B, Table S2). Breeding-ground maximum temperature anomaly was positively associated with tarsus length for immature *A. c. canadensis* (2.64 mm/°C [95% CrI: 0.46, 4.90]; Figure S3C, Table S2) but was not associated with immature *A. c. tabida* (Figure S3D, Table S2). Tarsus length of both subspecies showed no association with average breeding ground precipitation anomaly (Figure S3E, S3F, Table S2). Only immature A. c. canadensis showed evidence of subtle shape changes related to breeding-ground temperature. During years with hotter-than-average breeding seasons, immature *A. c. canadensis* exhibited longer than expected anterior culmens and tarsi for their body mass (Figure S3C, Table S2).

### Models controlling for winter sampling site within New Mexico

Mass models including only birds from the MRGV were largely consistent with models using the full dataset. Mass increased significantly over time for both *A. c. canadensis* (7.67 g/year [CrI: 4.19, 11.44]) and *A. c. tabida* (6.03 g/year [CrI: 2.62, 9.56]; Figure S5A, S5B, Table S1). Climate associations with *A. c. canadensis* mass also remained similar to full model estimates (Figure S5A, Table S1). MRGV-restricted tarsus models also showed similar estimates to full models, though the temporal trend in tarsus size in *A. c. canadensis* had a 95% CrI that included zero but an 80% CrI excluding zero (Figure S5C, Table S1). The temporal trend in *A. c. tabida* tarsus length remained significant with the MRGV-restricted dataset (0.23 mm/year [CrI: 0.11, 0.34]; Figure S5D, Table S1).

### Test for size change in largest and smallest partitions

In the tests in which we excluded intermediate values of tarsus length to avoid potential composition shifts in subspecies composition, the results were similar to those of the full dataset, despite decreased statistical power. Mass increased significantly over time in the smallest partition, comprising only *A. c. canadensis* (6.37 g/year [CrI: 3.62, 9.20]), as well as in the largest, comprising only *A. c. tabida* (7.99 g/year [CrI: 2.92, 12.83]; Figure S6A, S6B, Table S1). Climate associations with *A. c. canadensis* mass were also similar to full model estimates, though the 95% CrI for the temperature effect included zero (Figure S6A, Table S1). Tarsus models showed similar estimates, but the temporal trend for tarsus size in *A. c. canadensis* became non-significant (Figure S6C, Table S1). The increase in adult tarsus length over time for *A. c. tabida* remained significant with the reduced dataset (0.07 mm/year [CrI: 0.02, 0.13]; Figure S6D, Table S1).

## DISCUSSION

### Body-size increases despite warming

Over the past four decades, both subspecies of *A. canadensis* wintering in New Mexico have increased in body size, contrary to the declines predicted by Bergmann’s rule (Bergmann 1847) and documented in many other bird populations during recent climate warming (Yom-Tov 2001, Van Buskirk et al. 2010, Prokosch et al. 2019, Weeks et al. 2020, Ryding et al. 2024, Romano et al. 2025; Figures 2, 3, S3A, S3B; Tables S1, S2). Body mass increased by approximately 10% in adult *A. c. canadensis* and 5% in adult *A. c. tabida* over the study period (Figures 2, 3; Table S1). Increases in adult tarsus and posterior culmen lengths indicate structural growth rather than just accumulation of fat reserves (Bayly et al. 2021, Elowe and Gerson 2022, Bounas et al. 2025; Figures 2, 3, S3A, S3B; Tables S1, S2). Although body size declines have predominated in the recent literature, several studies have documented increases over decadal timescales. Goodman et al. (2012) reported increasing mass and wing length in small landbirds in California, while Neate-Clegg et al. (2024) documented similar increases in montane forest birds of the Congo Basin. Other studies, including Guillemain et al. (2010) on European dabbling ducks, have reported increases in body mass attributable to improvements in body condition rather than structural size. To our knowledge, our study provides the first evidence of a large-bodied waterbird increasing in both structural size and body mass over recent decades.

The two subspecies became larger in different ways: *A. c. canadensis* became substantially heavier relative to their structural size (Figures 2A, 2C, 3A; Table S1), whereas *A. c. tabida* became structurally larger and longer-legged without a sustained increase in body condition (Figures, 2B, 2D, 3B; Table S1). Our finding of stable body condition in *A. c. tabida* agrees with Vanausdall et al. (2026), who analyzed overlapping New Mexico hunter check-station records. Scaled mass index increased in both adult and immature *A. c. canadensis*, suggesting an improvement in energetic condition (Figures 3A, 4A, 4B, S3A, S3B; Tables S1, S2). *A. c. tabida* showed no sustained increase in body condition, despite increases in structural size (Vanausdall et al. 2026), excluding suspect mass data from 2012–2015 (Figures 3B, 4B, 4D, S3C, S3D; Tables S1, S2). *A. c. canadensis* breed primarily at high latitudes, where climatic shifts may lengthen growing seasons and increase food availability. They also undertake substantially longer migrations, which may make them more sensitive to changes in food availability and the energetic costs of migration. *A. c. tabida*, in contrast, breed at lower latitudes in the Rocky Mountains, undertake a shorter migration, and may be less sensitive to increases in food availability. Thus, although both subspecies increased in structural size over time, the greater increase in mass of *A. c. canadensis* suggests that improved food availability may have contributed differentially to its growth.

The increases in structural body size that we documented could have resulted from developmental plasticity, natural selection on heritable variation, or a combination of these processes. Because skeletal dimensions are largely established during the first few months of life, improved food availability during development could allow young cranes to attain larger adult body sizes without requiring genetic change. Immature cranes allowed us to examine climatic associations during the year of growth, but evidence for increasing structural size was limited. Immature *A. c. canadensis* became heavier and showed increasing body condition over time, but did not exhibit a significant increase in the multivariate index of structural size (Figure S3A; Table S2). We did find some evidence for changes in individual appendage measurements, including posterior culmen length, which could reflect temperature-dependent development or selection favoring longer appendages in warmer environments, consistent with Allen’s rule (Allen 1877, Baldwin et al. 2023; Figure S3A, S3C; Table S2). Allen (1877) also recognized that mechanisms other than natural selection could produce geographic variation in appendage proportions. Temperature-dependent developmental plasticity can produce similar morphological patterns without requiring genetic evolution or selection specifically favoring altered appendage length (Rodríguez and Barba 2016, Tabh and Nord 2023). Our smaller sample sizes of immature cranes limited statistical power, and the absence of significant structural-size trends in these birds does not rule out partial causation by developmental plasticity. Although our data cannot partition the effects of phenotypic plasticity and genetic evolution, we suspect that both processes have contributed to the documented morphological changes. Distinguishing their contributions will require genomic analyses and measurements of morphological development under different conditions.

Thermal physiology predicts that organisms living in warmer environments will have longer appendages relative to body size to facilitate heat dissipation, following Allen’s rule (Allen 1877). Warming-related increases in tarsus and bill length have been documented in a wide range of bird species (Campbell-Tennant et al. 2015, Weeks et al. 2020, Benham and Bowie 2021, Frӧhlich et al. 2023, Ryding et al. 2024). Evidence for shape change differed between subspecies and age classes. The increase in relative tarsus length in adult *A. c. tabida* may represent a temperature-related change in body shape consistent with Allen’s rule (Figure 3B; Table S1). Longer legs can facilitate heat dissipation (McQueen et al. 2023), which could be particularly advantageous for the larger-bodied, lower-latitude *A. c. tabida* under warming temperatures. We found limited evidence for comparable changes among immature cranes (Figure S3), suggesting that the relationship between temperature and appendage length is not a simple function of phenotypic plasticity. An alternative, but not mutually exclusive, explanation is that leg length has historically been constrained by exposure to cold temperatures during winter. *A. canadensis* often roost standing in shallow water or with their legs exposed during subfreezing nights. Longer legs could increase the costs of thermoregulation under these conditions, imposing a constraint on leg length that has weakened as winters have become warmer. We cannot distinguish these mechanisms, but both suggest that changing thermal conditions could influence body proportions independently of the processes driving overall increases in body size.

Our analyses revealed no significant temporal changes in wing chord in either subspecies, although the estimated trends were positive (Figures 3, S3; Tables S1, S2). Wing chord also showed no significant change relative to body mass, despite substantial increases in mass and structural size (Figures 3, S3; Tables S1, S2). This pattern contrasts with reports of decreasing body mass accompanied by increasing wing length in other migratory birds (Weeks et al. 2020, Jirinec et al. 2021). Disproportionate increases in wing length have been proposed to compensate for the aerodynamic consequences of changing body size (Weeks et al. 2020), but we might not expect such compensation if the energetic constraints of flight have become less limiting in cranes. The lack of detectable change in relative wing chord is consistent with, but does not establish, proportional change in wing chord and mass. One reason for the weak signal of increasing wing chord is that this measure combines skeletal dimensions, which are fixed during early development, with feather length, which can vary within individuals according to energetic condition during molt and subsequent feather wear (Pap et al. 2008, Pegan et al. 2026).

### Energetic constraints as the leading explanation

We propose that increasing body size in *A. canadensis* reflects a changing balance between selection favoring large bodies and the energetic constraints imposed by migratory flight. Jones and Witt (2014) proposed that crane body size evolution reflects opposing selective pressures associated with migration and sexual or social competition. *A. c. canadensis* are smaller than *A. c. tabida* despite breeding at higher latitudes. Their substantially longer migrations may impose particularly strong constraints on body size because the energetic costs and aerodynamic demands of migratory flight generally favor smaller bodies (Alerstam and Lindström 1990, Hedenström 2007). Opposing these constraints is sexual and social selection favoring larger body size. The extraordinary elongation of the trachea in cranes, which enhances the acoustic impression of large body size (Fitch 1999), provides evidence for a long evolutionary history of selection favoring large apparent size. This interpretation is consistent with the high levels of intraspecific aggression observed in *A. canadensis*, including territorial fighting among individuals and breeding pairs (Drewien 1973, Bennett and Bennett 1992), and with evidence that larger birds can be more successful in defending territories against conspecifics or predators (Price 1984). Environmental change could alter the balance between these opposing selective pressures. In particular, if food resources become more abundant or accessible during migration and winter, the energetic constraints favoring smaller bodies may be relaxed, allowing selection for larger size to proceed. The morphological response to agricultural food subsidies may have lagged behind the initial expansion of irrigated agriculture because *A. canadensis* populations remained severely depleted by overhunting until conservation measures facilitated their recovery (Sharp and Vogel 1992, Kruse et al. 2008). Small effective population sizes can reduce the efficacy of selection relative to genetic drift (Willi et al. 2006), potentially limiting evolutionary responses favoring larger body size. Subsequent population recovery may have increased the efficacy of selection while also intensifying sexual or social competition, thereby facilitating a delayed evolutionary response to the altered energetic landscape. This hypothesis generates two comparative predictions: First, the magnitude of evolutionary increases in body size following improvements in food availability should be positively related to migration distance, because longer-distance migrants are expected to experience stronger energetic constraints; second, taxa with greater relative tracheal elongation, which we propose as an indicator of the strength of sexual or social selection favoring large apparent body size, should show stronger increases in body size when energetic constraints are relaxed. The first prediction is consistent with the greater proportional mass increase in *A. c. canadensis;* both should be tested across more crane populations and species that differ in migration distance, tracheal morphology, and access to anthropogenic food resources.

The historic expansion of irrigated agriculture along crane migration routes and on wintering grounds may have relaxed energetic constraints that had limited crane body size for most of their evolutionary history. Waste grain provides a critical source of calories for *A. canadensis*. Irrigated agricultural landscapes also provide a broader range of food resources by expanding habitats where cranes can forage for nutrient-rich invertebrates, small vertebrates, and plants (Boggie et al. 2018). Before European colonization, Pueblo peoples cultivated ∼15,000– 25,000 acres in the Middle Rio Grande Valley, using floodwater farming, irrigation, and other techniques (Scurlock 1998). Subsequent agricultural development expanded the cultivated landscape, and similar transformations occurred in other major river valleys used by cranes during migration and winter, including the upper Colorado River Basin and San Luis Valley (National Research Council et al. 2007, Smith and Andersson 2025). During the twentieth century, irrigation infrastructure and agricultural development established the extensive agricultural landscapes that cranes use today, although further expansion has been constrained in recent decades by the availability of water (Pearson et al. 2024). Thus, the increases in crane body size that we documented cannot be readily attributed to an expansion of irrigated agriculture that occurred during our study period. However, the earlier transformation of these river valleys may have created favorable energetic conditions for larger body size, even if *A. canadensis* populations of the interior west were too small at the time to undergo an adaptive evolutionary response (Willi et al. 2006). More recent changes in agricultural practices and deliberate food provisioning may also have contributed to improved energetic conditions. In the Middle Rio Grande Valley, corn production specifically intended to support wintering cranes began in the early 1990s, providing a key additional food resource during our study period (Boggie et al. 2018, 2023; Donnelly et al. 2021). Together, these processes provide a plausible, but untested, explanation for parallel increases in body size.

Warmer temperatures may have indirectly favored larger body size by lengthening growing seasons and increasing net primary production at high latitudes (Yom-Tov and Geffen 2011; Figure 1C, 1D). Increased primary productivity can improve food availability, particularly for young birds during critical developmental periods, allowing them to attain larger adult body sizes (Searcy et al. 2004, Hinzman et al. 2005, Goodman et al. 2012, Dubos et al. 2018, Neate-Clegg et al. 2024).

Warmer winter temperatures could also alleviate energetic demands by reducing thermoregulatory costs, allowing cranes to retain greater body mass throughout the winter (Guillemain et al. 2010). Milder winters may also increase access to food by reducing the duration of frozen ground. These effects could be particularly important in agricultural landscapes used during migration and winter.

In sum, warming could have improved energetic conditions through several possible pathways that remain to be directly tested, even as the direct thermoregulatory predictions of Bergmann’s rule would favor smaller body size.

### Suspect mass data from 2012–2015

The apparent decline in *A. c. tabida* mass during 2012– 2015 coincided with the most severe hot drought in the Rocky Mountains during our study (Huang et al. 2026) and a reduction in population size (Thorpe 2025). Multi-year *declines* in condition following extreme climatic events have been documented elsewhere (Barbeaux et al. 2020, McCloy et al. 2023). including Northern Cardinals following Hurricane Harvey (McCloy et al. 2023). Reduced breeding-ground food availability cannot be ruled out (Andrew et al. 2018, Weeks et al. 2022). Rocky Mountain Population estimates over the past four decades have been positively associated with breeding-ground moisture conditions, as measured by Palmer’s z-index (adjusted R² = 0.13, P = 0.02; Figure S7), and previous studies have documented reduced recruitment during drought (Drewien et al. 1995, Gerber et al. 2015). However, the apparent decline, averaging as much as 821 g below the long-term trend, strains plausibility. Vanausdall et al. (2026) chose to exclude the 2011–2015 check-station data from their analysis of *A. c. tabida* body condition because of suspected measurement errors associated with turnover in NMDOW personnel who conducted the data collection. Our investigation revealed a spike in the coefficient of variation for mass values (Figure S8) and greatly diminished correlation between mass and tarsus length during 2012–2015 (Figure S9). Mass recovered by 2016, and neither other morphometric measurements nor mass of A. c. canadensis showed a corresponding decline. On balance, we seriously doubt the validity of the mass data for *A. c. tabida* from these four years, but found no comparable evidence implicating other measurements or the other subspecies. We therefore emphasize analyses excluding these suspect mass data.

### Implications for management

Sandhill Crane hunting was prohibited for Mid-Continent Population *A. c. canadensis* from 1916 to 1960 and for Rocky Mountain Population *A. c. tabida* from 1916 to 1981, after which regulated hunting resumed with careful monitoring of population status (Sharp et al. 2005). These restrictions facilitated population recovery. Hunting could also impose selection on body size if hunters preferentially harvest larger individuals, as has been documented in other harvested wildlife populations (Fenberg and Roy 2008). Size-selective harvesting would generally be expected to lead toward smaller rather than larger body size over time; thus, selection imposed by hunting would tend to oppose the increases in structural size that we observed. Although the proportions of the two subspecies among harvested cranes approximately reflect their occurrence in wintering flocks (Jones and Witt 2012), this does not rule out size-selective harvest within subspecies. We have no direct evidence that hunter selectivity has changed over time, and therefore consider it an unlikely explanation for the observed increases in structural size. Body condition of hunted waterfowl is known to vary with hunting method (Szymanski et al. 2013), but there is no evidence of this being the case for cranes, which are also hunted by a mix of jump shooting and decoy methods.

The long-term hunter check-station records were collected to assess subspecies composition and implement harvest quotas that protect the relatively small Rocky Mountain Population of *A. c. tabida*. Interpreting these records requires consideration of changes in sampling, measurement, and population composition. New Mexico hunters have historically brought cranes of both subspecies to check stations in approximately the same proportions as their occurrence in the wintering population, typically about 80% *A. c. tabida* and 20% *A. c. canadensis* (Jones and Witt 2012). Our principal findings were also robust to several potential sources of methodological bias. Student’s t errors reduced the influence of outliers. The principal trends were generally robust when we accounted for uncertainty in sex classification (Figure S2), restricted the analyses to birds harvested in the Middle Rio Grande Valley (Figure S5), and excluded intermediate-sized individuals that could plausibly have been incorrectly assigned to subspecies (Figure S6). Another alternative explanation that we cannot rule out is a shift in the geographic origins of cranes wintering in New Mexico. For example, an increasing contribution of *A. c. tabida* breeding in the U.S. Rocky Mountains, rather than adjacent areas of southern Canada, could produce an apparent increase in average body size. Similarly, a shift in the composition of New Mexico wintering *A. c. canadensis* from Arctic coastal breeding populations toward the slightly larger birds of interior Alaska and northwestern Canada could contribute to the observed size trend. Although we have no evidence for such shifts, this possibility could be tested in the future using genomic or stable isotope analyses of museum specimens collected over time. Continued collection of morphological measurements, combined with information on breeding origins, habitat use, and population dynamics, could help determine the extent to which the changes documented here reflect evolutionary responses, developmental plasticity, and shifts in population composition, while also informing management practices.

## CONCLUSIONS

Over the past four decades, both subspecies of Sandhill Cranes wintering in New Mexico have increased substantially in body mass and structural size, despite climate warming that would otherwise predict decreasing body size under thermoregulatory explanations of Bergmann’s rule. The parallel increases in these two taxa are particularly striking because they breed in different environments and differ considerably in migration distance and body size. We propose that these changes reflect, at least in part, a relaxation of the energetic constraints that historically limited body size in migratory cranes, allowing selection favoring larger bodies to shift population means. The expansion of irrigated agriculture along migration routes and on wintering grounds over the past several centuries, followed by the recovery of crane populations from historical declines and more recent deliberate food provisioning, may have created conditions favoring larger body size. The greater proportional increase in mass and condition among *A. c. canadensis*, which undertake longer migrations, is consistent with this hypothesis. However, we cannot be certain of the extent to which the observed morphological changes could also reflect developmental plasticity or shifts in the geographic composition of wintering populations. Our proposed mechanism could be tested through comparisons among crane populations and species, including migratory cranes in Asia, that differ in migration distance, relative tracheal elongation, and access to agricultural food resources.

Predicting morphological responses to environmental change will require understanding how climate, resource availability, migration, and sexual or social selection interact to determine body size in individual species. Our results demonstrate that decreasing body size is not a universal response to contemporary warming, and suggest that human modifications of the energetic landscape may have important consequences for avian morphology across generations. Integrating continued morphological monitoring with genomic, demographic, and behavioral data will help distinguish these mechanisms. Our study demonstrates the importance of long-term check-station records and the contributions of conservation-minded hunters, whose cooperation has made it possible to document morphological changes that would otherwise have gone undetected.

## Acknowledgements.

We dedicate this paper to Dr. Mason Cline (1981–2026), a valued colleague and friend who made essential contributions to the development of the data used in this study. We thank the many individuals who helped to operate the hunter check stations over the years, including but not limited to: Barry Hale, Janelle M. Ward, Casey Cardinal, Grant Beauprez, Jason Kitting, Brenda Ramos Villanueva, Jessie Williamson, Diana Macias, David Tan, Selina Bauernfeind, Andrew Johnson, Matthew Baumann, LyAndra Lujan, Trinity Casaus, Serina Brady, Tina Guo, & Paige Handley. We also thank the Bernardo Wildlife Management Area staff, including Michael Chavez, Dominic Chavez, David Silva, Milnor Lucero.

## Ethics statement

This work was conducted under UNM IACUC Protocol No. 25-201558-MC.

## Author contributions

C.R.G. conducted the analyses. C.R.G., O.M.T., and C.C.W. drafted the manuscript. All authors contributed to data collection and revised the manuscript.

## Data Depository

TBD.

