## Supplement for "Increasing body size over four decades in the Sandhill Cranes (*Antigone canadensis*)"

### Supplementary Material

### SUPPLEMENTARY METHODS

Vanausdall et al. 2026, justified the exclusion of mass values from 2012–2015 citing personnel changes at hunter check stations. We conducted analyses on mass values from these years to diagnose data quality issues. While remaining agnostic with regards to the cause of the decline in *A. c. tabida* mass values from 2012–2015, we formally tested whether the 2012–2015 data represented a structural breakpoint in *A. c. tabida* body mass. To do this, we fitted segmented regression models specifying a single breakpoint and three breakpoints, respectively, to model the suspected dip and recovery scenario using the segmented package in R (Muggeo 2008) and used AIC to compare these against a linear model that distinguished the period of observed mass decline with a binary indicator and simple linear model with no breakpoints. Model comparison confirmed that the 2012–2015 mass decline in *A. c. tabida* represented a transient anomaly in the dataset. The linear model with a binary indicator for 2012–2015 observations substantially outperformed both the simple linear trend ($\Delta AIC = 805$ and the single breakpoint model ($\Delta AIC = 718$) and performed comparably to the three-breakpoint segmented regression ($\Delta AIC = 70$). The dip coefficient indicated that *A. c. tabida* harvested during 2012–2015 averaged 821 g lighter than predicted by the overall trend (95% CI: [-877, 776]; Figure S1).

The introduction of new measuring protocols or measures may also be evident in patterns of measurement variance. We calculated annual coefficient of variation (CV) of mass values across the dataset. Variance in mass values was substantially elevated in *A. c. tabida*. CV values showed a peak from 2012 to 2015 for both male and female *A. c. tabida* corresponding to low-mass years (Figure S8). This period of elevated variance in mass could have biological underpinnings, as extreme drought conditions on the breeding grounds could exaggerate population wide differences among local foraging resources and individual body composition and health.

Because we only observed the 2012-2015 decrease in mass data, we investigated the correlation between mass and the skeletal measure tarsus. Mass and tarsus should scale proportionately to one another and even bird that have lost muscle and fat mass should still show a positive correlation between these measures. We calculated annual average Pearson correlation coefficients for adult male and female birds of each subspecies separately. We observed a systemic drop in the correlation coefficient between mass and tarsus during this time period. In 2013 and 2015 the correlation between mass and tarsus became negative for male *A. c. tabida* and approached zero for female birds (Figure S9). This decoupling provided the most compelling support for data quality issues.

**Table S2.** Parameter estimates for models of adult birds. All models include sex as a fixed effect and year as a random effect (not reported). All estimates are mean posterior values and back-transformed to original measurement units when applicable. 95% credible intervals (CrI) are reported in square brackets. Bayesian $R^2$ indicates explanatory power of model and nu indicates the variance of the year random effect variance. Parameter estimates whose 95% CrI do not cross zero are bolded.

| Subspecies | Response | Dataset | N | Intercept | Year trend | Temperature | Precipitation | $R^2$ | nu |
|---|---|---|---|---|---|---|---|---|---|
| *A. c. canadensis* | anterior culmen residuals | | 1645 | -0.0027 [-0.0121, 0.0066] | $-6.27e^{-04}$ [$-1.43e^{-03}$, $2.24e^{-04}$] | – | – | 0.0718 [0.0488, 0.0966] | 7.9 |
| | anterior culmen | | 1645 | 58.0 [57.5, 58.5] | 0.0073 [-0.0338, 0.0502] | – | – | 0.0705 [0.0552, 0.0879] | 2.5 |
| | mass | middle tarsi measures excluded | 996 | 3014 [2984, 3041] | **6.37 [3.62, 9.20]*** | -32.3 [-66.9, 1.3] | **-1.41 [-2.77, -0.11]*** | 0.307 [0.270, 0.340] | 5.2 |
| | mass | MRGV birds only | 1059 | 3104 [3066, 3148] | **7.7 [4.2, 11.4]*** | -39.0 [-83.1, 4.9] | **-2.27 [-3.90, -0.67]*** | 0.191 [0.168, 0.213] | 2 |
| | mass | | 1668 | 3081 [3052, 3111] | **7.8 [5.2, 10.5]*** | **-35.2 [-67.8, -3.0]*** | **-1.65 [-2.92, -0.34]*** | 0.217 [0.196, 0.238] | 2.5 |
| | PC1 (mass + linear measures) | | 1641 | -0.463 [-0.562, -0.363] | **0.0186 [0.0103, 0.0271]*** | -0.037 [-0.135, 0.057] | `$-2.83e^{-03}$ [$-6.66e^{-03}$, $1.16e^{-03}$] | 0.0326 [0.0211, 0.0452] | 2.4 |
| | PC1 (linear skeletal measures) | | 1641 | -0.380 [-0.481, -0.276] | **0.0101 [0.0021, 0.0185]*** | – | – | 0.0261 [0.0144, 0.0404] | 2.7 |
| | log(residuals posterior culmen) | | 1649 | $1.48e^{-03}$ [$-6.28e^{-03}$, $9.13e^{-03}$] | $-1.27e^{-04}$ [$-7.38e^{-04}$, $4.91e^{-04}$] | – | – | 0.0609 [0.0401, 0.0864] | 8.7 |
| | posterior culmen | | 1649 | 70.0 [69.6, 70.5] | **0.0546 [0.0179, 0.0948]*** | – | – | 0.0769 [0.0613, 0.0925] | 2.4 |
| | SMI | | 1668 | 3127 [3096, 3162] | **6.66 [3.63, 9.61]*** | **-43.8 [-79.7, -6.4]*** | **-2.04 [-3.47, -0.57]*** | 0.229 [0.206, 0.252] | 3 |
| | tarsus | middle tarsi measures excluded | 996 | 176 [175, 176] | 0.031 [-0.044, 0.101] | – | – | 0.080 [0.052, 0.112] | 5 |
| | tarsus | MRGV birds only | 1059 | 182 [180, 183] | 0.064 [-0.031, 0.155] | – | – | 0.080 [0.049, 0.115] | 21 |
| | log(residuals tarsus) | | 1668 | $2.43e^{-03}$ [$-3.48e^{-03}$, $8.28e^{-03}$] | $1.09e^{-04}$ [$-3.70e^{-04}$, $6.11e^{-04}$] | – | – | 0.0406 [0.0227, 0.0603] | 6.6 |
| | tarsus | | 1668 | 181 [180, 183] | **0.098 [0.009, 0.187]*** | – | – | 0.091 [0.066, 0.118] | 14.9 |
| | log(residuals wing chord) | | 1666 | $-6.39e^{-04}$ [$-5.07e^{-03}$, $3.99e^{-03}$] | $-2.99e^{-04}$ [$-7.11e^{-04}$, $1.52e^{-04}$] | $3.43e^{-04}$ [$-5.06e^{-03}$, $5.64e^{-03}$] | $-4.51e^{-05}$ [$-2.45e^{-04}$, $1.53e^{-04}$] | 0.0693 [0.0456, 0.0937] | 9.6 |
| | wing.chord | | 1666 | 450 [447, 452] | 0.061 [-0.141, 0.263] | -1.12 [-3.73, 1.41] | -0.072 [-0.172, 0.028] | 0.210 [0.182, 0.239] | 6.4 |
| *A. c. tabida* | log(residuals anterior culmen) | | 6247 | $2.61e^{-03}$ [$-4.41e^{-03}$, $9.90e^{-03}$] | $-7.66e^{-05}$ [$-6.60e^{-04}$, $4.98e^{-04}$] | – | – | 0.0498 [0.0403, 0.0601] | 7 |
| | anterior culmen | | 6736 | 80.9 [80.3, 81.5] | 0.0217 [-0.0317, 0.0743] | – | – | 0.171 [0.157, 0.185] | 5.4 |
| | mass | middle tarsi measures excluded | 1860 | 5212 [5138, 5284] | **8.0 [2.9, 12.8]*** | -5.3 [-67.0, 55.7] | 0.42 [-2.00, 2.71] | 0.208 [0.179, 0.235] | 6.5 |
| | mass | MRGV birds only | 6038 | 4950 [4910, 4989] | **6.03 [2.62, 9.56]*** | -3.5 [-48.2, 43.2] | 0.68 [-1.01, 2.33] | 0.362 [0.349, 0.376] | 4.9 |

| Subspecies | Response | Dataset | N | Intercept | Year trend | Temperature | Precipitation | $R^2$ | nu |
|---|---|---|---|---|---|---|---|---|---|
| | mass | | 6326 | 4943 [4905, 4981] | **6.71 [3.58, 9.86]*** | -6.7 [-48.9, 35.8] | 0.65 [-0.94, 2.19] | 0.340 [0.327, 0.354] | 4.3 |
| | mass | including low mass years (2012–2015) | 6824 | 4830 [4723, 4942] | -0.5 [-10.4, 9.7] | -41 [-169, 100] | -0.99 [-5.28, 3.65] | 0.380 [0.366, 0.393] | 4.1 |
| | PC1 (mass + linear measures) | | 6230 | 0.041 [-0.057, 0.139] | **0.0201 [0.0116, 0.0289]*** | 0.004 [-0.107, 0.114] | $2.16e^{-03}$ [$-2.01e^{-03}$, $6.17e^{-03}$] | 0.0317 [0.0247, 0.0394] | 4.8 |
| | PC1 (linear skeletal measures) | | 6719 | -0.0050 [-0.0896, 0.0777] | **0.0151 [0.0082, 0.0226]*** | – | – | 0.0234 [0.0173, 0.0298] | 5.3 |
| | log(residuals posterior culmen) | | 6263 | $7.57e^{-04}$ [$-4.00e^{-03}$, $5.40e^{-03}$] | $1.84e^{-04}$ [$-2.03e^{-04}$, $5.94e^{-04}$] | – | – | 0.0247 [0.0175, 0.0324] | 7.7 |
| | posterior culmen | | 6752 | 97.2 [96.8, 97.6] | **0.0410 [0.0107, 0.0733]*** | – | – | 0.175 [0.162, 0.188] | 5.3 |
| | SMI | | 6326 | 4949 [4902, 4995] | 2.66 [-1.44, 6.77] | -14.4 [-64.5, 39.4] | 0.62 [-1.29, 2.73] | 0.373 [0.360, 0.386] | 4.8 |
| | tarsus | middle tarsi measures excluded | 1860 | 248 [247, 249] | **0.072 [0.017, 0.127]*** | – | – | 0.0468 [0.0308, 0.0648] | 4 |
| | tarsus | MRGV birds only | 6038 | 229 [228, 231] | **0.230 [0.112, 0.344]*** | – | – | 0.311 [0.295, 0.326] | 12 |
| | log(residuals tarsus) | | 6326 | $-6.44e^{-04}$ [$-6.61e^{-03}$, $5.54e^{-03}$] | **6.87e-04 [$1.72e^{-04}$, $1.20e^{-03}$]*** | – | – | 0.103 [0.090, 0.116] | 12.7 |
| | tarsus | | 6824 | 230 [228, 231] | **0.224 [0.120, 0.320]*** | – | – | 0.296 [0.281, 0.311] | 10.7 |
| | log(residuals wing chord) | | 6316 | $-1.84e^{-04}$ [$-2.84e^{-03}$, $2.59e^{-03}$] | $4.55e^{-06}$ [$-2.31e^{-04}$, $2.45e^{-04}$] | – | – | 0.0298 [0.0220, 0.0384] | 9.3 |
| | wing chord | | 6814 | 509 [507, 510] | 0.106 [-0.028, 0.245] | 0.52 [-1.09, 2.19] | 0.0366 [-0.0222, 0.0968] | 0.273 [0.259, 0.287] | 7.5 |

**Table S2.** Parameter estimates for models of immature birds. All models include sex as a fixed effect and year as a random effect (not reported). All estimates are mean posterior values and back-transformed to original measurement units when applicable. 95% credible intervals (CrI) are reported in square brackets. Bayesian $R^2$ indicates explanatory power of model and nu indicates the variance of the year random effect variance. Parameter estimates whose 95% CrI do not cross zero are bolded.

| Subspecies | Response | N | Intercept | Year trend | Temperature | Precipitation | $R^2$ | nu |
| --- | --- | --- | --- | --- | --- | --- | --- | --- |
| *A. c. canadensis* | log(residuals anterior culmen) | 316 | -0.0010 [ -0.0140, 0.0124] | `$-7.28e^{-05}$ [ $-1.15e^{-03}$, $1.09e^{-03}$] | **0.0142 [ 0.0011, 0.0278]*** | $4.06e^{-05}$ [ $-5.08e^{-04}$, $5.73e^{-04}$] | 0.087 [ 0.025, 0.163] | 11 |
| | anterior culmen | 316 | 54.0 [ 53.2, 54.8] | 0.056 [ -0.004, 0.121] | 0.64 [ -0.03, 1.37] | -0.0129 [ -0.0436, 0.0169] | 0.102 [ 0.052, 0.165] | 5.8 |
| | mass | 323 | 2793 [ 2736, 2852] | **9.9 [ 5.2, 14.2]*** | -20.1 [ -69.0, 29.2] | **-2.36 [ -4.52, -0.24]*** | 0.196 [ 0.141, 0.252] | 4.2 |
| | PC1 (mass + linear measures) | 316 | -0.097 [ -0.412, 0.219] | 0.0226 [ -0.0030, 0.0490] | 0.183 [ -0.107, 0.475] | -0.0052 [ -0.0182, 0.0072] | 0.096 [ 0.037, 0.168] | 7.5 |
| | PC1 (linear skeletal measures) | 316 | -0.074 [ -0.373, 0.222] | 0.0143 [ -0.0103, 0.0395] | 0.230 [ -0.068, 0.522] | -0.0034 [ -0.0151, 0.0090] | 0.107 [ 0.046, 0.175] | 7.5 |
| | log(residuals posterior culmen) | 317 | -0.0003 [ -0.0115, 0.0114] | $2.28e^{-04}$ [ $-7.59e^{-04}$, $1.23e^{-03}$] | 0.0106 [ -0.0005, 0.0214] | $1.73e^{-04}$ [ $-2.63e^{-04}$, $6.07e^{-04}$] | 0.064 [ 0.017, 0.128] | 10.8 |
| | posterior culmen | 317 | 65.4 [ 64.5, 66.4] | **0.097 [ 0.018, 0.184]*** | 0.49 [ -0.42, 1.36] | -0.0069 [ -0.0442, 0.0303] | 0.144 [ 0.079, 0.212] | 7.5 |
| | SMI | 323 | 2802 [ 2751, 2856] | **10.7 [ 6.4, 15.0]*** | **-59 [ -106, -11]*** | **-2.79 [ -4.90, -0.78]*** | 0.231 [ 0.174, 0.289] | 3.9 |
| | log(residuals tarsus) | 323 | 0.0016 [ -0.0118, 0.0138] | `$-9.00e^{-04}$ [ $-2.03e^{-03}$, $2.01e^{-04}$] | **0.0171 [ 0.0051, 0.0295]*** | $2.61e^{-04}$ [ $-2.24e^{-04}$, $7.87e^{-04}$] | 0.127 [ 0.060, 0.200] | 11.3 |
| | tarsus | 323 | 178 [ 175, 180] | -0.056 [ -0.267, 0.155] | **2.64 [ 0.46, 4.90]*** | 0.0019 [ -0.0945, 0.0984] | 0.184 [ 0.112, 0.259] | 23.3 |
| | log(residuals wing chord) | 323 | 0.0020 [ -0.0078, 0.0114] | `$-2.57e^{-04}$ [ $-1.13e^{-03}$, $6.47e^{-04}$] | 0.0045 [ -0.0055, 0.0152] | $4.40e^{-05}$ [ $-3.59e^{-04}$, $4.81e^{-04}$] | 0.167 [ 0.092, 0.243] | 20.1 |
| | wing chord | 323 | 437 [ 433, 442] | 0.067 [ -0.387, 0.482] | 1.22 [ -3.45, 6.17] | -0.052 [ -0.252, 0.155] | 0.272 [ 0.198, 0.343] | 20.9 |
| *A. c. tabida* | log(residuals anterior culmen) | 795 | 0.0013 [ -0.0127, 0.0162] | $8.19e^{-05}$ [ $-1.13e^{-03}$, $1.36e^{-03}$] | 0.0043 [ -0.0107, 0.0194] | $1.81e^{-04}$ [ $-3.97e^{-04}$, $7.60e^{-04}$] | 0.114 [ 0.077, 0.156] | 7.6 |
| | anterior culmen | 848 | 76.5 [ 75.3, 77.7] | 0.053 [ -0.049, 0.159] | 0.08 [ -1.16, 1.35] | 0.0186 [ -0.0257, 0.0651] | 0.171 [ 0.131, 0.209] | 4.8 |
| | mass | 808 | 4622 [ 4565, 4676] | 2.62 [ -1.88, 7.51] | 26.8 [ -28.5, 74.7] | 1.73 [ -0.26, 3.59] | 0.193 [ 0.154, 0.234] | 4.7 |
| | PC1 (mass + linear measures) | 847 | -0.025 [ -0.267, 0.202] | 0.0077 [ -0.0105, 0.0269] | 0.042 [ -0.167, 0.246] | 0.0065 [ -0.0011, 0.0144] | 0.0567 [ 0.0304, 0.0894] | 4.2 |
| | PC1 (linear skeletal measures) | 847 | 0.003 [ -0.194, 0.208] | 0.0085 [ -0.0080, 0.0267] | 0.051 [ -0.158, 0.237] | 0.0061 [ -0.0014, 0.0131] | 0.0555 [ 0.0292, 0.0871] | 4.8 |
| | log(residuals posterior culmen) | 796 | 0.0030 [ -0.0071, 0.0129] | `$-8.00e^{-05}$ [ $-9.20e^{-04}$, $7.08e^{-04}$] | -0.0012 [ -0.0110, 0.0084] | $1.62e^{-05}$ [ $-3.61e^{-04}$, $4.03e^{-04}$] | 0.067 [ 0.034, 0.104] | 23.5 |
| | posterior culmen | 850 | 92.7 [ 91.8, 93.7] | 0.024 [ -0.053, 0.103] | -0.027 [ -0.880, 0.865] | 0.0180 [ -0.0153, 0.0489] | 0.143 [ 0.108, 0.180] | 4.6 |
| | SMI | 808 | 4620 [ 4552, 4681] | 4.64 [ -0.30, 9.73] | -7.3 [ -75.7, 50.9] | 1.51 [ -1.03, 3.76] | 0.246 [ 0.199, 0.291] | 11.9 |
| | log(residuals tarsus) | 808 | `$-1.54e^{-03}$ [ $-7.49e^{-03}$, $4.45e^{-03}$] | `$-1.63e^{-04}$ [ $-6.43e^{-04}$, $3.28e^{-04}$] | $2.89e^{-03}$ [ $-2.65e^{-03}$, $8.43e^{-03}$] | `$-6.60e^{-05}$ [ $-2.81e^{-04}$, $1.51e^{-04}$] | 0.0529 [ 0.0228, 0.0873] | 12.1 |
| | tarsus | 862 | 230 [ 228, 231] | 0.030 [ -0.098, 0.177] | 1.00 [ -0.60, 2.39] | 0.0173 [ -0.0391, 0.0692] | 0.175 [ 0.131, 0.218] | 14.1 |
| | log(residuals wing chord) | 807 | $1.33e^{-04}$ [ $-5.07e^{-03}$, $5.35e^{-03}$] | `$-1.16e^{-04}$ [ $-5.20e^{-04}$, $2.74e^{-04}$] | $3.72e^{-04}$ [ $-4.54e^{-03}$, $5.26e^{-03}$] | `$1.55e^{-04}$ [ $-3.59e^{-05}$, $3.54e^{-04}$] | 0.068 [ 0.033, 0.105] | 24.9 |
| | wing chord | 861 | 500 [ 497, 503] | 0.094 [ -0.141, 0.350] | 0.02 [ -2.99, 2.79] | 0.079 [ -0.026, 0.175] | 0.186 [ 0.142, 0.230] | 9.8 |

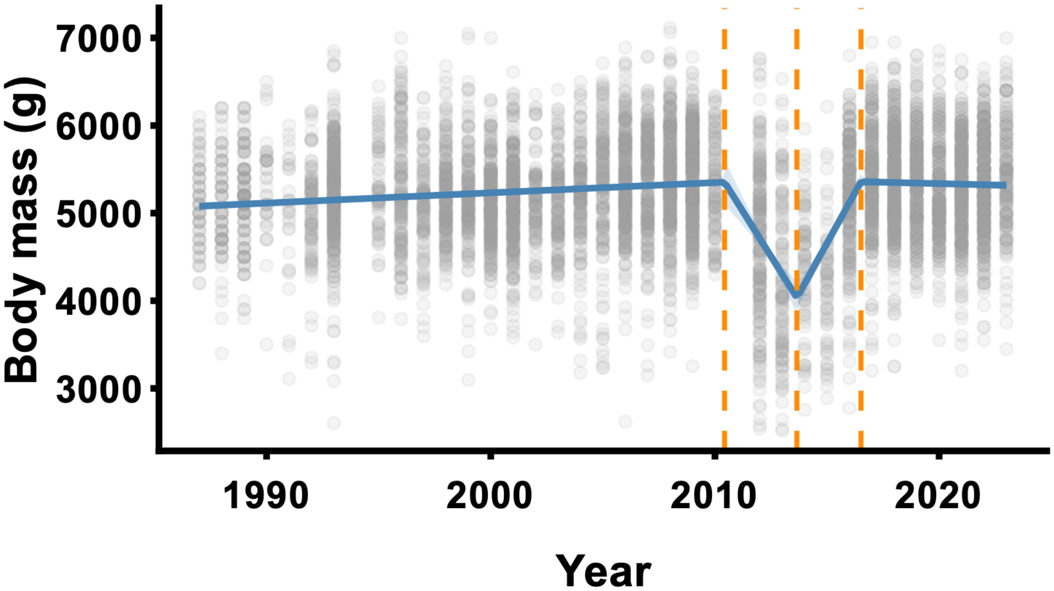


**Figure S1.** Breakpoint regression on body mass over time for adult *A. c. tabida* over time. Grey points show individual mass measurements. Solid blue line shows model predicted average mass through time. Light blue shading shows 95% CI. Vertical orange dashed lines show bounds of break point in data between 2012 and 2015.

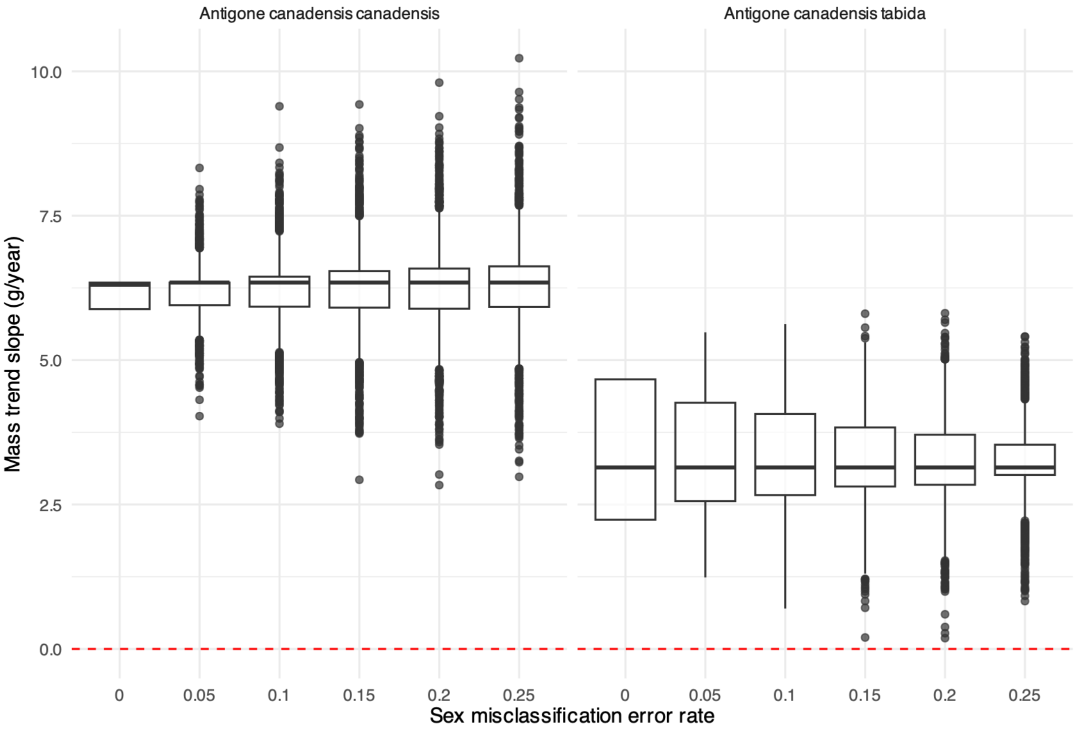



**Figure S2.** Sensitivity of temporal body mass trends to simulated sex misidentification for *A. c. canadensis* and *A. c. tabida*. At each error rate (0%, 5%, 10%, 15%, 20%, 25%), sex labels were randomly reassigned and ordinary least-squares mass–year slopes recalculated (500 iterations per rate). Boxes span the interquartile range with thick horizontal bars at the median slope; whiskers extend to the 2.5th and 97.5th percentiles; points indicate values beyond this range. The red dashed line indicates a slope of zero. Slope estimates remained stable across all tested error rates, indicating that temporal trends are robust to sex misidentification rates well beyond the observed 2.2%.

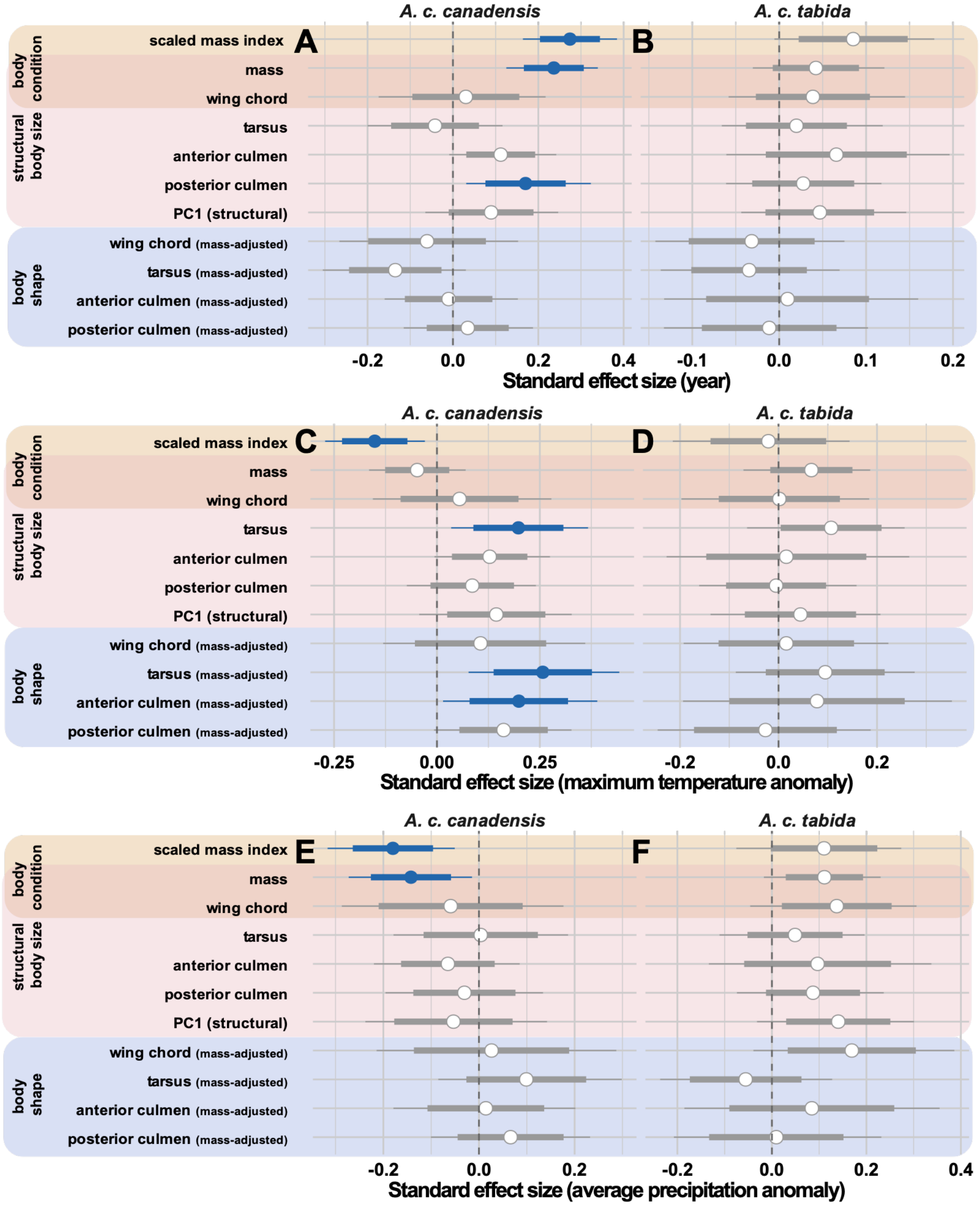


**Figure S3.** Standardized effect sizes from posterior parameter estimate of response variables per standard deviations of year (**A**, **B**), maximum temperature anomaly (**C**, **D**), and average precipitation anomaly (**E**, **F**). Highlighting indicates response variables associated with body condition (scaled mass index, mass, and wing chord highlighted in orange), structural body size (mass, wing chord, tarsus length, anterior culmen length, posterior culmen length and PC1 (structural) highlighted in pink), and body shape (allometrically-corrected wing chord, tarsus length, anterior culmen length, and posterior culmen length highlighted in purple) of immature *A. c. canadensis* (**A**, **C**, **E**) and *A. c. tabida* (**B**, **D**, **F**). Note that mass and wing chord are included in both body condition and structural body size categories. All posterior estimates from Bayesian mixed models with year and sex as predictors. Models for some body condition response variables included climate predictors. Points represent posterior means; thick and thin horizontal bars represent 80% and 95% credible intervals (CrI), respectively. Blue indicates parameters whose 95% CrI excludes zero; grey indicates non-significant effects. Note that mass, SMI, and body shape variable model estimates for immature *A. c. tabida* estimated from models excluding anomalous low-mass years (2012–2015).

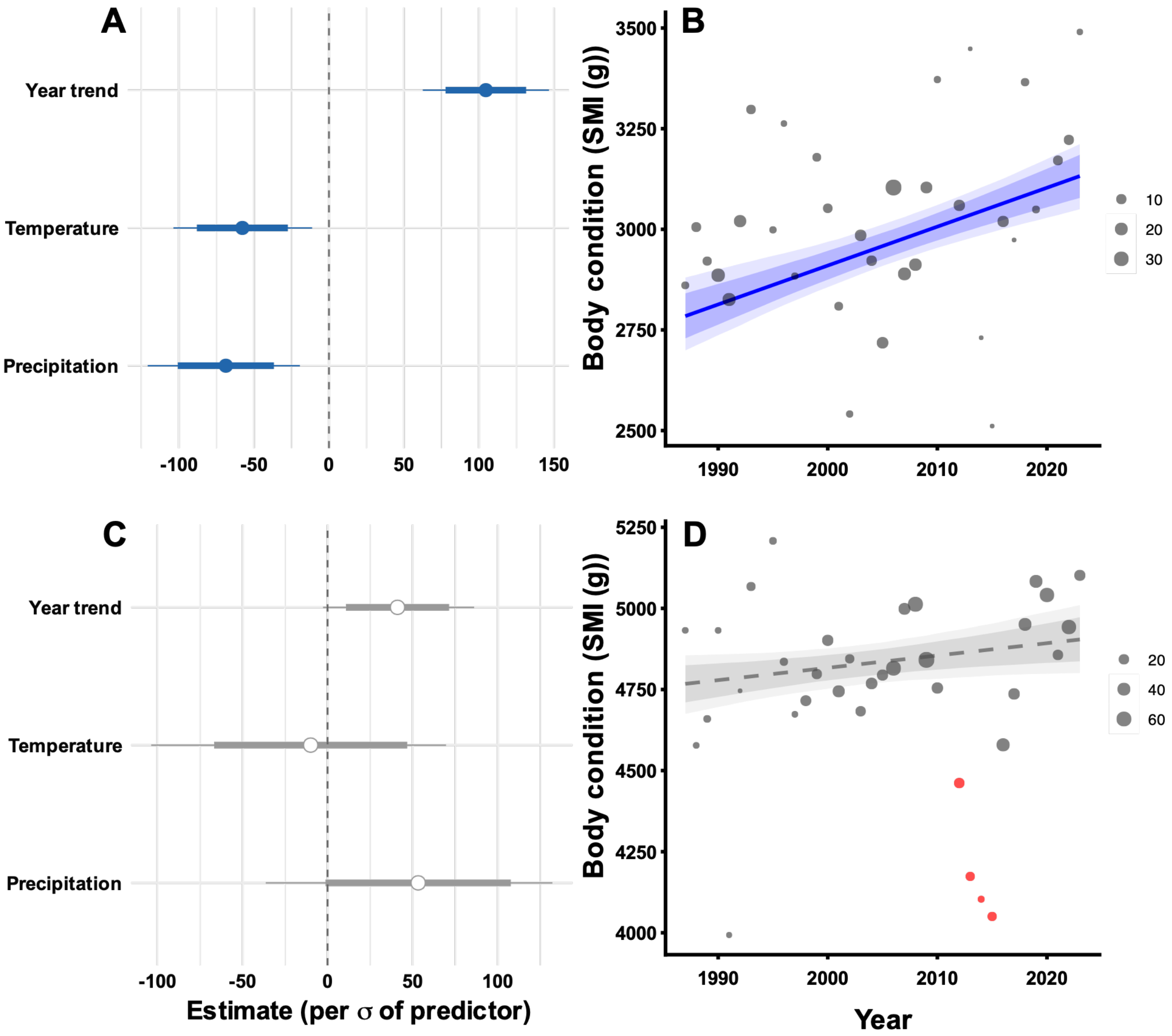


**Figure S4**. Temporal trends and climatic in body condition represented by standardized mass index (SMI) for A. *c. canadensis* (**A, B**) and *A. c. tabida* (**C, D**). Panels (**A**) and (**C**) show posterior parameter estimates from Bayesian mixed models (year trend, breeding ground maximum temperature anomaly, breeding ground precipitation anomaly, and sex) with all predictors centered and scaled to unit standard deviation. Points represent posterior means; thick and thin horizontal bars represent 80% and 95% credible intervals (CrI), respectively. Parameters whose 95% CrI excludes zero are shown in blue. Panels **B** and **D** show population-level predicted SMI trends over time, with climate variables held at their mean values and year-level random intercepts excluded. Solid blue lines indicate trends where the year parameter 95% CrI excludes zero; dashed grey lines indicate non-significant trends. Red circles in panel **D** indicate anomalous low-mass years for *A. c. tabida* which were removed prior to calculating SMI. Dark and light shading represent 80% and 95% CrI, respectively. Points show annual mean SMI scaled by sample size. Relative sample size of points indicated by legends to left of panels (**B, D**).

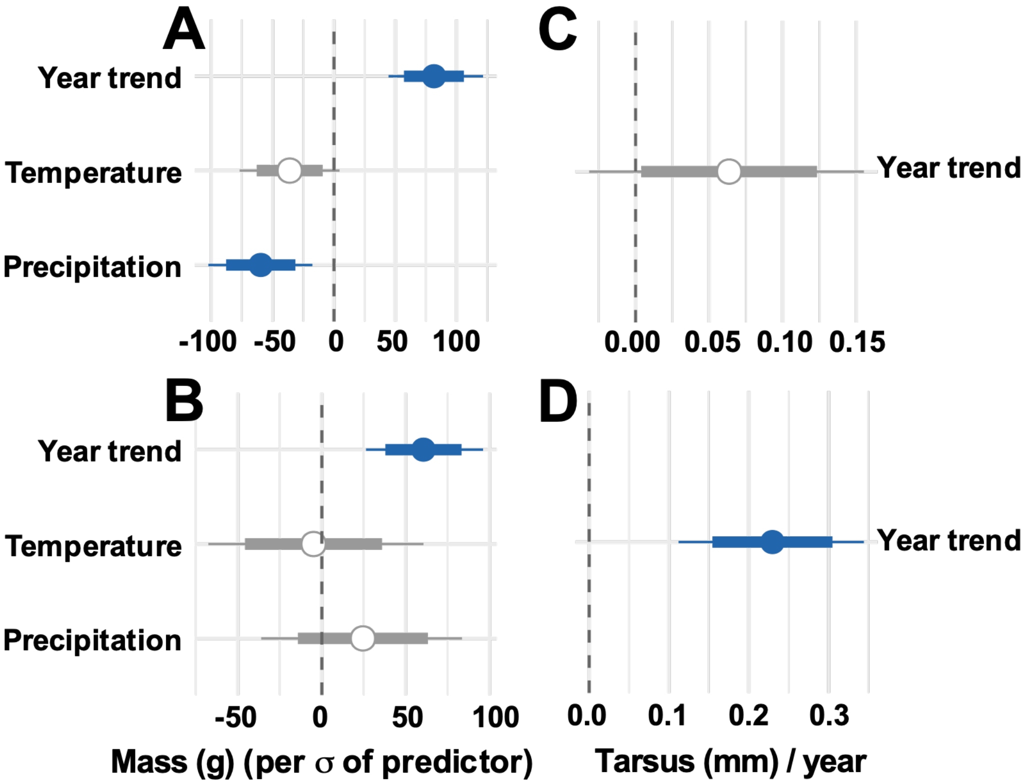



**Figure S5.** Posterior estimates of adult mass and tarsus response models from datasets restricted to birds harvested from only the Middle Rio Grande Valley (MRGV). Estimates for *A. c. canadensis* (**A, C**) and *A. c. tabida* (**B, D**) generated from base models including sex fixed effects and a random effect of year. Mass response models (**A, B**) include temporal and climate covariates with all predictors centered and scaled to unit standard deviation. Tarsus models (**C, D**) only include year fixed effect in addition to base model estimates transformed to mm units. Points represent posterior means; thick and thin horizontal bars represent 80% and 95% credible intervals (CrI), respectively. Parameters whose 95% CrI excludes zero are shown in blue.

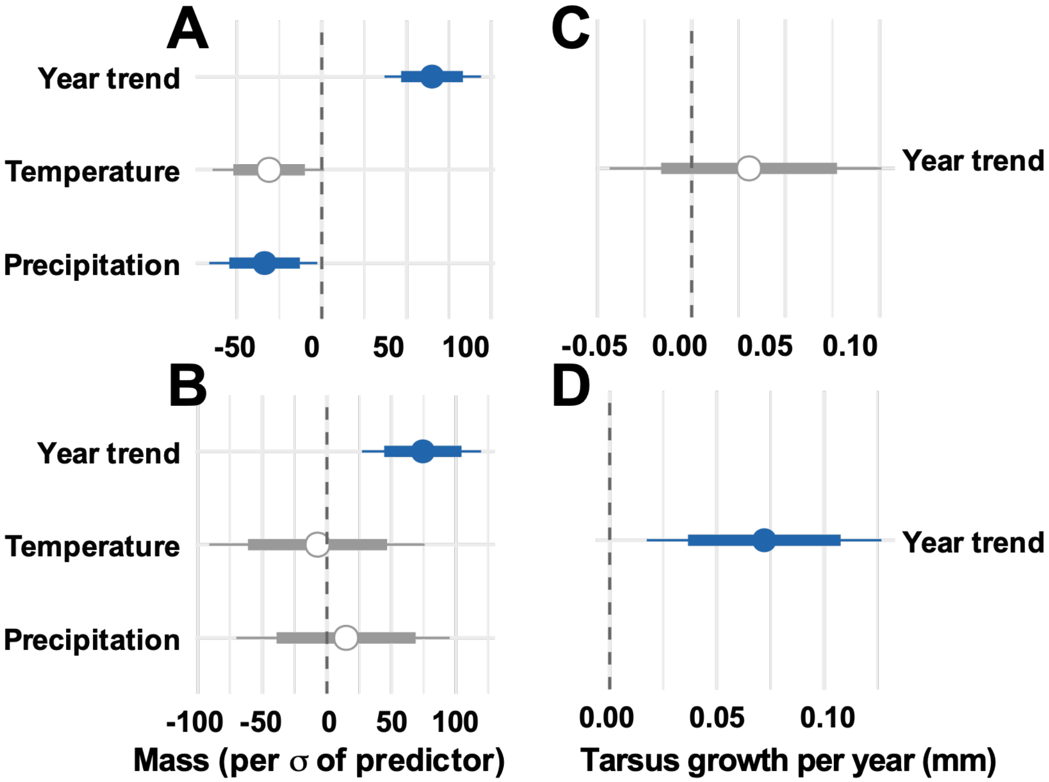


**Figure S6.** Posterior estimates of adult mass and tarsus response models from dataset excluding intermediate tarsus values. Estimates for *A. c. canadensis* (**A, C**) and *A. c. tabida* (**B, D**) generated from base models including sex fixed effects and a random effect of year. Mass response models (**A, B**) include temporal and climate covariates with all predictors centered and scaled to unit standard deviation. Tarsus models (**C, D**) only include year fixed effect in addition to base model estimates transformed to mm units. Points represent posterior means; thick and thin horizontal bars represent 80% and 95% credible intervals (CrI), respectively. Parameters whose 95% CrI excludes zero are shown in blue.

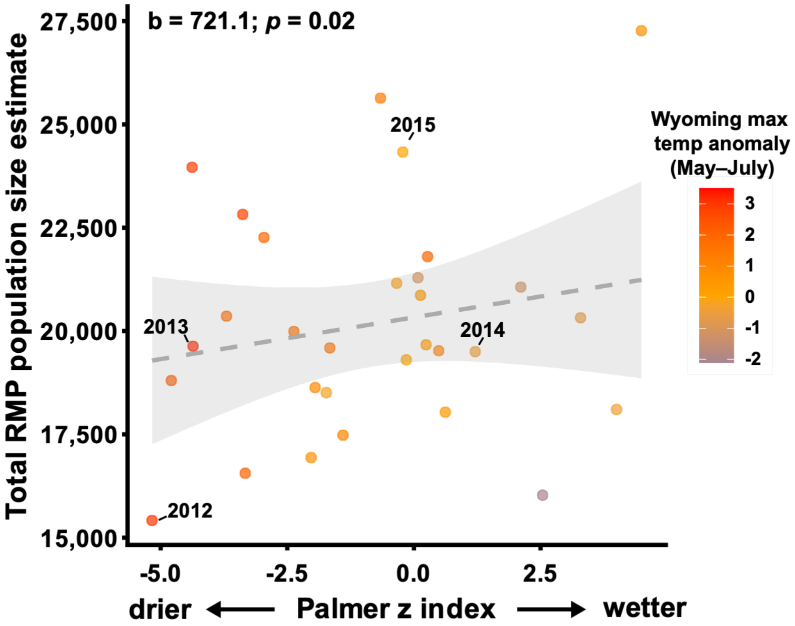


**Figure S7.** Relationship between the annual Rocky Mountain Population (RMP) population size estimate of greater sandhill cranes (*A. c. tabida*) and measure of drought severity (Palmer z index) for Wyoming. Dashed grey line and shaded bands show model predicted average and confidence intervals of population size at given Palmer z index value. Slope estimate and P-value from linear model are presented in top left. Points are shaded by Wyoming maximum temperature anomaly during breeding season (May–July). Warmer colors indicate above average maximum temperatures, while cooler colors indicate below average maximum temperatures. The beginning of anomalous low mass years (2012) is labeled showing extreme drought and heat conditions.

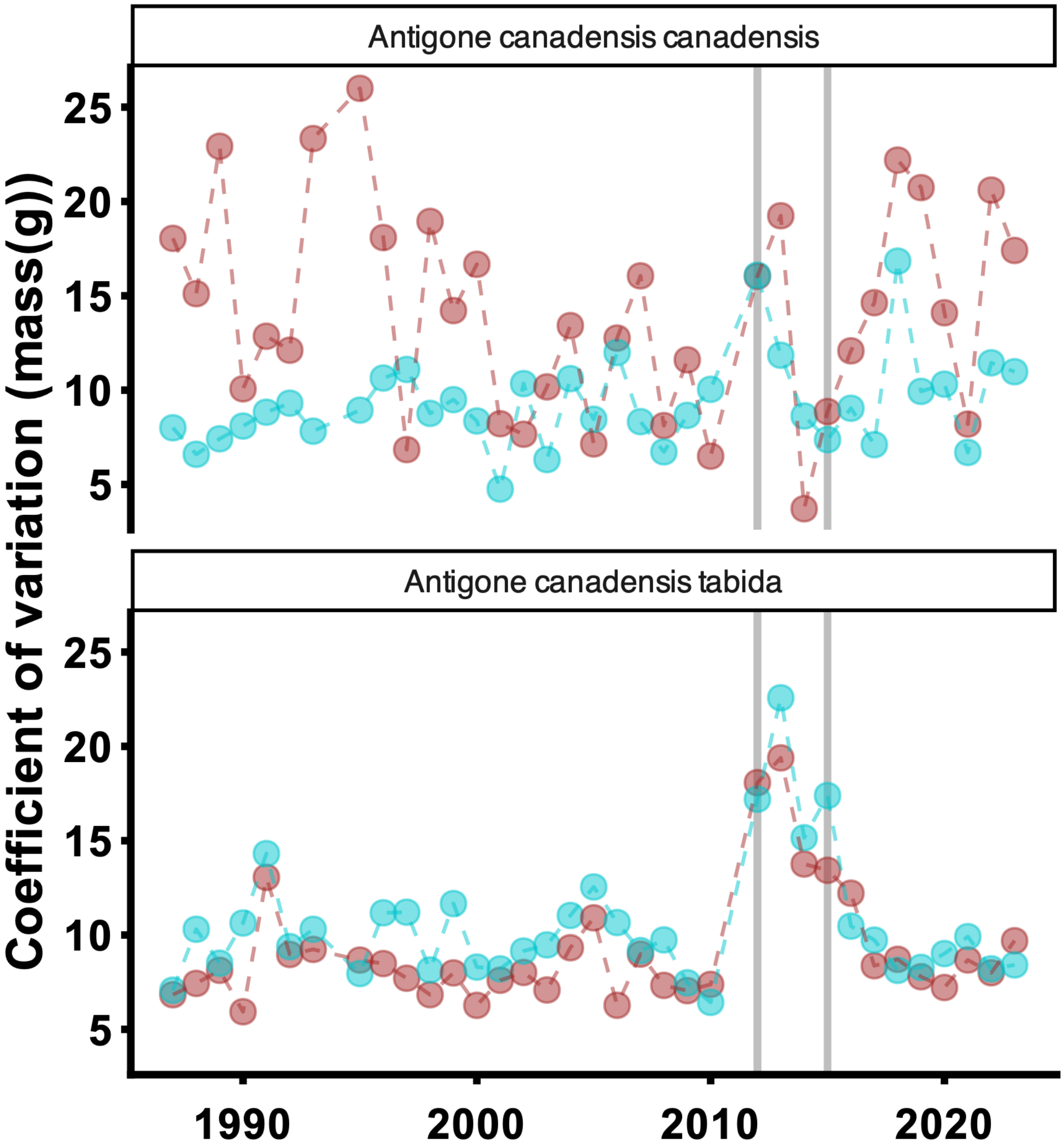


**Figure S8.** Points show annual coefficient of variation in adult mass for each subspecies and sex (female: red, male: turquoise). Dashed lines connect annual points to aid visualization. Solid gray vertical lines indicate *A. c. tabida* low-mass years.

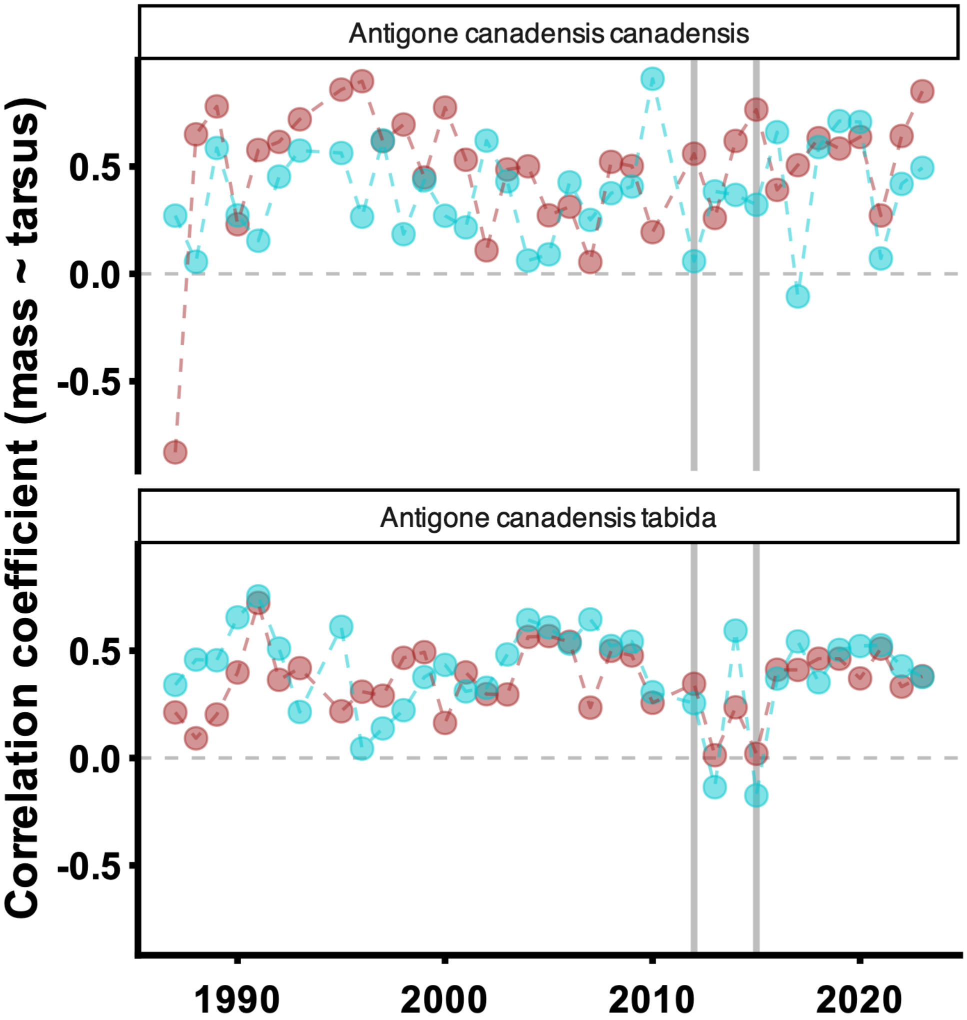


**Figure S9.** Points show annual Pearson correlation coefficient between adult mass and tarsus for each subspecies and sex (female: red, male: turquoise). Dashed lines connect annual points to aid visualization. Solid gray vertical lines indicate *A. c. tabida* low-mass years.
